# Recurrent Malignant States and Altered Intercellular Communication in Primary and Lung Metastatic Osteosarcoma

**DOI:** 10.64898/2026.12.01.770421

**Authors:** Elizabeth Kim, Alfred Kao, Kypros J. Dereschuk, Wei Tse Li, Daniel J. John, Maarouf A. Saad, Jessica Wang-Rodriguez, Weg M. Ongkeko

**Author notes:** These authors contributed equally (Elizabeth Kim, Alfred Kao).

## Abstract

**Background:** Pulmonary metastasis is a leading cause of mortality in osteosarcoma. While single-cell studies have begun to identify malignant transcriptional states and tumor microenvironment populations, it remains unclear whether lung metastasis is characterized by distinct malignant states or changes in states present in primary osteosarcoma.

**Methods:** An osteosarcoma single-cell RNA-sequencing cohort of 13 primary and 9 lung metastasis samples were integrated using Seurat and scVI. Malignant cells were identified with SCEVAN and characterized by gene markers and pathway analyses. CellChat was used to assess inferred intercellular signaling between primary and metastatic osteosarcoma. Spatial validation was performed on an independent Visium cohort of 9 primary and 12 lung metastasis samples, and an independent single-cell RNA-sequencing cohort of 2 primary and 2 lung metastasis samples were used to validate the malignant subclusters.

**Results:** The integrated cohort contained 162,802 cells and identified six computational subclusters with distinct transcriptional states, including proliferative, chondroblastic, and interferon-signaling subtypes. These malignant states were represented across primary and lung metastatic OS and differed by pathway activity. Metastatic OS showed a greater inferred number and strength of cell-cell interactions, including lung epithelial cell VEGF signaling with endothelial cells and the reduction of detectable MHC-II signaling with myeloid cells. Spatial transcriptomics demonstrated localized malignant state features, including spatial concordance between the proliferative subcluster and hypoxia, as well as the interferon-associated subcluster and EMT. The recurrent malignant states were further reproduced in the single-cell RNA-sequencing validation cohort using reference mapping and unsupervised analysis.

**Conclusion:** Across human single-cell RNA-sequencing and spatial transcriptomic cohorts, recurrent malignant transcriptional states were reliably detected in both primary and lung metastatic osteosarcoma. Lung metastases were differentiated by altered intercellular communication patterns, suggesting that metastatic progression is associated with remodeling of the tumor microenvironment surrounding shared malignant states.

**Highlights:**

- Primary and lung metastatic osteosarcoma share recurrent malignant states
- Chondroblastic, proliferative, and interferon-associated states were identified
- Spatial transcriptomics supports interpatient heterogeneity and state localization
- Lung metastases show VEGF signaling and reduction of myeloid MHC-II signaling

## 1. Introduction

Osteosarcoma (OS) is the most common bone malignancy in children and young adults, with pulmonary metastasis as the most common site of distant metastasis and cause of mortality in OS [1-2]. Although the 5-year survival rate for patients with localized disease is approximately 60-70%, survival decreases to 10-30% with metastatic disease [2]. Around 15-20% of patients at diagnosis have lung metastasis, and up to 40% of patients will subsequently develop lung metastases with an initial diagnosis of localized OS [3]. Despite the clinical importance of pulmonary metastasis, the cellular and molecular differences between primary and lung metastatic OS remain underexplored.

Single-cell RNA-sequencing (scRNA-seq) has revealed insights into the cellular heterogeneity of OS. Previous studies have identified malignant osteoblastic and chondroblastic transcriptional subpopulations along with immune, stromal, and endothelial cell types within the tumor microenvironment [4-7]. More recently, studies integrating scRNA-seq and spatial transcriptomics (ST) have demonstrated that OS cell populations occupy distinct regions and undergo changes in cellular composition and interactions during disease progression [8-10]. These studies demonstrate the heterogeneity of malignant cells and the role of the tumor microenvironment in OS progression.

However, it remains unclear whether lung metastasis is associated with distinct malignant transcriptional states or with changes in the context of states already present in primary OS. Previous studies have reported enrichment of malignant subpopulations with OS lung metastasis and the conservation of heterogeneous malignant transcriptional states across bone and lung colonizing OS [4,6]. Recently, a multi-species scRNA-seq and spatial analysis further suggested that malignant states can be conserved across primary and metastatic sites, while metastatic lesions undergo remodeling of tumor-host interactions [11]. This supports the possibility that lung metastasis may be characterized less by the emergence of new malignant states and more by changes in how those states interact with the surrounding microenvironment.

In this study, we integrated multiple independent human scRNA-seq datasets to assess the reproducibility and characteristics of malignant transcriptional states across primary and lung metastatic OS. We assembled a meta-atlas of over 160,000 cells, among the largest harmonized human osteosarcoma scRNA-seq cohorts spanning both primary and lung metastatic disease to date, and validated malignant states across an independent scRNA-seq cohort, spatial transcriptomics, and bulk clinical outcome data. Using rigorous quality control, batch correction, and integration methods, we sought to consolidate and build upon current understanding of interpatient heterogeneity and conserved malignant states between primary and lung metastasis osteosarcoma. Malignant subclusters were characterized by marker gene expression and pathway activity, while inferred intercellular communication was used to assess differences between OS sites. We hypothesized that primary and lung metastatic OS would share recurrent malignant states, while lung metastatic OS would be associated with changes in intercellular communication involving these states.

## 2. Methods

### 2.1. scRNA-seq datasets and preprocessing

Publicly available OS scRNA-seq datasets were obtained from the Gene Expression Omnibus (GEO). The discovery cohort included 13 primary and 9 lung metastatic OS samples from GSE152048 (n=7 primary, n=2 lung metastasis), GSE162454 (n=6 primary), and GSE270231 (n=7 lung metastasis). A separate scRNA-seq dataset, GSE318840, containing 2 primary and 2 lung metastatic OS samples, was used as the validation cohort. Only primary OS and lung metastatic OS samples were utilized from each dataset.

Individual samples were preprocessed independently using Seurat (v5.5.1) in R (v4.6.1) [12]. Seurat objects were created using min.cells = 3 and min.features = 200. Quality control filtering retained cells that had greater than 200 and less than 6,000 detected genes, less than 20% mitochondrial transcript, and less than 30,000 total RNA counts. DoubletFinder (v2.0.6) was then applied [13]. The optimal pK was selected using BCmvn, and only singlets were kept for subsequent analyses. In total, our integrated osteosarcoma scRNA-seq atlas included 162,802 cells following filtering and preprocessing.

### 2.2. Malignant cell identification using SCEVAN

Single CEll Variational Aneuploidy aNalysis (SCEVAN; v1.0.3) was utilized to infer malignant cell status from the raw scRNA-seq RNA counts based on inferred aneuploidy profiles [14]. SCEVAN was run independently for each sample prior to integration, and cells were labelled as tumor, normal, or filtered.

### 2.3. scRNA-seq integration and cell type annotation

Following preprocessing and SCEVAN malignancy identification, samples were merged into one Seurat object. Integration and batch correction were performed via single-cell Variational Inference (scVI) using the Seurat wrapper package SeuratIntegrate and the IntegrateLayers() function (v0.4.1) [15-16]. SeuratIntegrate runs scVI (v1.5.0.post1), downloaded on a conda environment, in the native Rstudio environment via the reticulate package (v1.46.0). Cell type populations were annotated manually using a comprehensive list of canonical marker genes collected from previous literature on OS scRNA-seq [5-10].

Using Seurat’s FeaturePlot() function, we determined and manually annotated clusters corresponding to T/NK Cells (IL7R, CD3D, NKG7, CD3E, GZMK, GZMA, TRAC, CD3G, TRBC1), myeloid Cells (CD74, CD14, FCGR3A, LYZ, CD163, MS4A7, S100A9, APOE, C1QA, CD68), osteoblasts (COL1A1, CDH11, RUNX2, IBSP, CLEC11A, ALPL, SATB2), osteoclasts (TOP2, PCNA, MKI67, COL1A1, CDH11, RUNX2, CDK1, TYMS), mesenchymal stem cells (CXCL12, SFRP2, MME), Myoblasts (MYLPF, MYL1, DES, MYBPC2), endothelial cells (PECAM1, VWF, EGFL7, CDH5, CLDN5, CD34, CAV1, CLEC14A, PLVAP), plasma cells (JCHAIN, IGHG1, IGLC2, IGHG4), mast cells (MS4A2, TPSB2, TPSAB1, CPA3), fibroblasts (COL1A1, LUM, DCN, FBLN1, ACTA2, TAGLN, COL3A1, COL6A1, FAP), and B Cells (CD79A, MS4A1, IGHM, CD19, BANK1) (Supplementary Figures S1-12, Supplementary Table S1). Gene markers for unresolved clusters were characterized using the FindMarkers function, allowing us to identify populations of alveolar epithelial cells (SFTPB, ITGB6, SFTA3), plasmacytoid dendritic cells (CLEC4C, LRRC26, LILRA4, TCL1A), and erythrocytes (HBD, HBB, HBA1, HBA2).

Osteoblast and fibroblast populations showed transcriptional overlap due to their shared mesenchymal developmental origin and expression of many of the same genes. SCEVAN inferred malignancy was therefore considered along with canonical marker expression. Small clusters of non-malignant mesenchymal populations were classified as non-malignant mesenchymal/stromal cells.

### 2.4. Malignant OS subclustering and integration

Following malignancy inference and cell type annotation, we filtered our integrated scRNA-seq object for all cells labeled by SCEVAN as “Tumor” and by manual annotation as “Osteoblasts (OS)”. The resulting subset included 40,994 malignant osteoblast cells that were reintegrated using scVI. Dimensional reduction and clustering resulted in six subclusters at a resolution of 0.18. Marker genes for malignant subclusters were identified using Seurat FindAllMarkers() and used to characterize the transcriptional profile of each subcluster (Supplementary Table S2).

### 2.5. Malignant subcluster pathway analyses

Pathway activity across malignant subclusters was assessed using Gene Set Variation Analysis (GSVA; v2.6.6) and fast Gene Set Enrichment Analysis (fgsea; v1.38.0) [17-18]. Hallmark gene sets were obtained from the Molecular Signatures Database (MSigDB; release 2026.1.Hs) using the msigdbr package (v26.1.0) [19]. GSVA calculated relative enrichment scores for hallmark pathways across malignant subclusters. Gene sets containing 10-500 genes were kept for analysis. For fgsea, genes were ranked by average log2 fold change for each subcluster, and enrichment of hallmark gene sets were analyzed using fgseaMultilevel(). Gene sets containing 15-500 genes were included with eps = 0. Pathways with Benjamini-Hochberg (BH) procedure adjusted p-values <0.05 were considered significantly enriched.

### 2.6. Intercellular communication analysis

Cell-cell communication was inferred using CellChat (v2.2.0) [20]. Following the aforementioned preprocessing and annotation steps, primary (n=13) and lung metastatic (n=9) samples were merged by condition and analyzed separately. Communication probabilities at the ligand-receptor pair and pathways level were computed using the triMean method. Inferred pathways were included only if they had at least 10 signaling cells in each cell type group. Communication probabilities and pathway signaling were inferred across annotated cell populations, and comparative analyses were performed to assess the differences between primary versus metastatic sites.

### 2.7. Trajectory analysis using Monocle3

Trajectories of malignant cells were inferred using Monocle3 (v1.4.27) [21]. The scVI integrated UMAP was transferred to Monocle3, and a principal graph was learned on that representation. Graph node Y_142, located in subcluster 1, was selected as the pseudotime root based on its proliferative profile, corresponding with precedent studies that report that proliferative clusters represent the beginning of osteoblast differentiation process [6,22,23]. Moran’s I was utilized to examine the association between gene expression and inferred trajectory. Results from this analysis are included in Supplementary Figure 15.

### 2.8. Spatial transcriptomic validation

Spatial transcriptomic validation was performed using GSE293065 (n=9 primary, n=12 lung metastasis) dataset from GEO. The samples were processed using the 10x Genomics Visium Spatial Platform, which captures profile spots of 55 micrometer diameter. Cell2Location (v0.1.5) is a high-throughput, reference-based cell type deconvolution used to estimate abundances within spatial spots [24]. The integrated and manually annotated scRNA-seq cohort was used as a reference. Each spatial sample was run for 30,000 epochs.

Spot-specific pathway scores were calculated using the UCell package (v2.12.0), based on the MSigDB hallmark gene sets for hypoxia, angiogenesis, and epithelial-mesenchymal transition (EMT) [25]. Spatial colocalization between continuous variables was quantified using Lee’s L statistics, through the Voyager package (v1.10.0). Lee’s L ranges from -1 to +1, with +1 indicating perfect positive colocalization and -1 indicating perfect negative colocalization.

Permutation-based Lee’s L statistics were calculated using calculateBivariate() with 999 simulations and random seed of 123 to ensure reproducibility.

### 2.9. Bulk RNA-seq survival analysis

Bulk RNA-seq data from the Therapeutically Applicable Research to Generate Effective Treatments (TARGET) OS cohort were accessed from the UCSC Xena Browser (n=88 samples), and linked clinical information was downloaded from the NCI Genomic Data Commons (GDC) Data Portal. Gene panels were created from top marker genes of specific malignant subclusters, and GSVA was performed to calculate per-sample scores using a gene set from the top markers of each subcluster of interest. Patients were stratified into high and low tertile groups. Overall survival was assessed using Kaplan-Meier survival curves and compared between groups using the log-rank test.

### 2.10. Independent scRNA-seq validation

The GSE318840 scRNA-seq dataset from GEO was utilized as a validation cohort (n=2 primary, n=2 lung metastasis). Samples underwent the aforementioned preprocessing procedure and malignant cell identification. Two validation analyses were then performed. First, Seurat reference mapping and label transfer was performed on the validation malignant cells using the malignant cell discovery cohort as the reference. Second, malignant osteoblast/fibroblastic cells from the validation cohort were independently integrated and clustered. GSVA and fgsea pathway analyses were performed to characterize the validation clusters.

## 3. Results

### 3.1. Osteosarcoma cellular landscape defined by single-cell profiling

Multiple OS single-cell RNA-sequencing (scRNA-seq) datasets were integrated using sample-level quality control, doublet removal, and scVI batch correction. The integrated cohort contained 162,802 cells from multiple patients with primary and/or lung metastatic OS (Figure 1A-C). Cell populations were annotated based on canonical marker expression, including osteoblast, myeloid, and NK/T cells (Figure 1D). Expression of the canonical markers across the annotated cell populations supported the cell type assignment (Figure 1E and Figures S1-S12). SCEVAN was used to infer malignant cells from nonmalignant cells and defined the malignant cell population for downstream analyses based on inferred aneuploidy profiles (Figure 1F).

**Figure 1.**
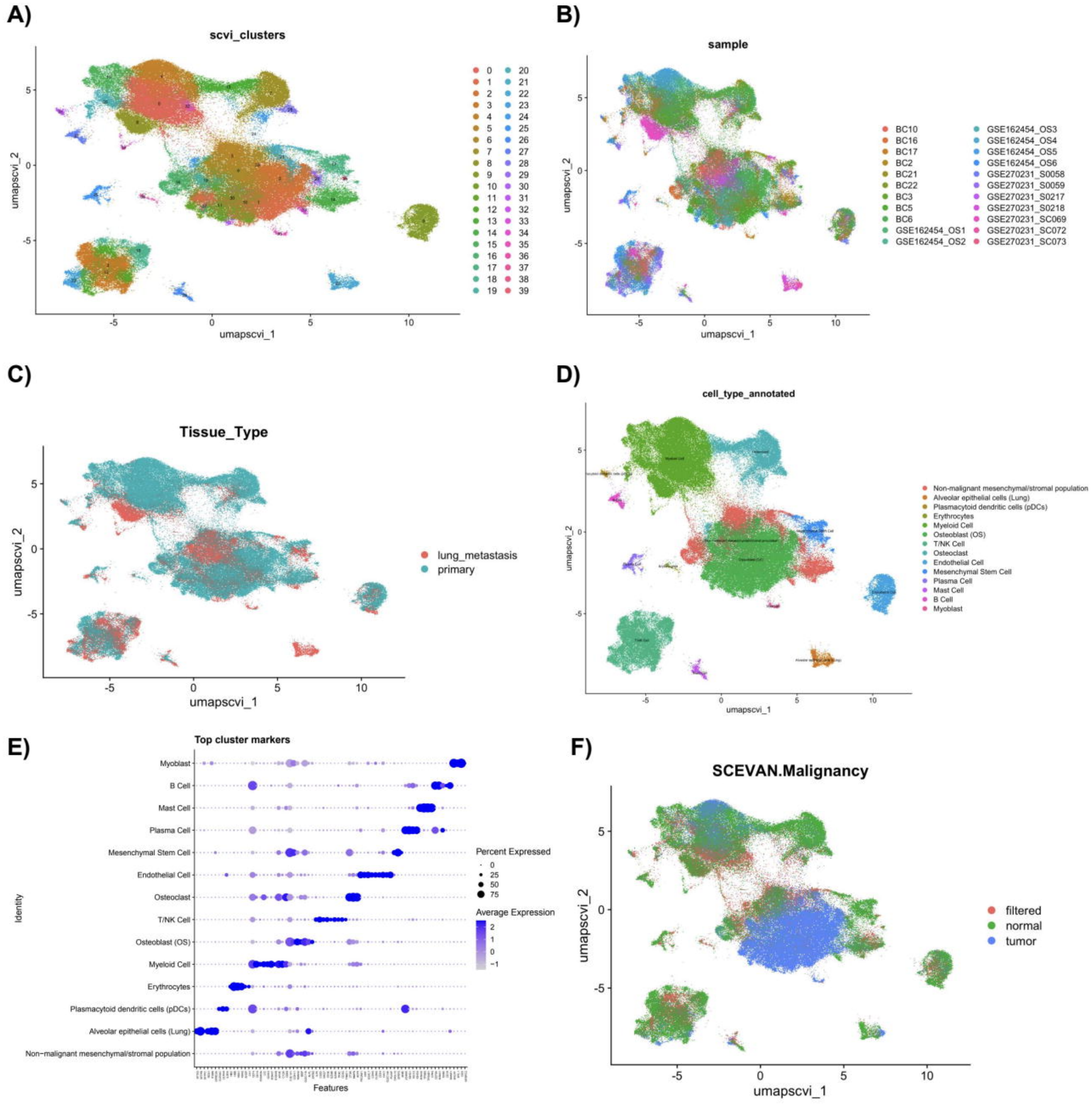
Integrated single-cell landscape and malignant cell identification. UMAP visualization of integrated scRNA-seq cohort colored by **(A)** scVI-derived subclusters, **(B)** sample ID, **(C)** tissue type, and **(D)** annotated cell types. **(E)** Dot plot showing expression of canonical marker genes across cell types. **(F)** UMAP showing SCEVAN-inferred cell classification.

### 3.2. Malignant osteosarcoma subclusters exhibit distinct transcriptional states

Malignant cells were integrated and clustered independently, resulting in six distinct subclusters (Figure 2A). Cluster marker gene expression analysis revealed distinct transcriptional profiles for each subcluster (Figure 2B). Gene Set Variation Analysis (GSVA) and Fast Gene Set Enrichment Analysis (fgsea) were then performed to assess pathway activity across the malignant subclusters (Figure 2C). Subcluster 0 showed prominent expression of the genes SPP1, IBSP, and SERPINF1. In contrast, subcluster 1 expressed proliferation-related genes (TOP2A, BIRC5, UBE2C) [27], and displayed enrichment of mitotic spindle, E2F targets, and G2M checkpoint pathways. Subcluster 2 expressed chondroblastic markers (COL9A2, SOX9, ACAN) [26], and was enriched for hypoxia and glycolysis pathways. Subcluster 3 was enriched for interferon-associated pathways and expressed interferon-related genes, such as IFIT1 and IFIT3; GSVA also found subcluster 3 to be enriched for epithelial-mesenchymal transition (EMT). Subclusters 4 and 5 represent significantly smaller malignant cell populations. Subcluster 4 was enriched for immune response pathways (complement pathway, inflammatory response), while subcluster 5 was found to be enriched for the MYC and mTOR oncogenic signaling pathways. Bulk RNA-sequencing survival analyses were performed for subcluster-associated marker genes (Figure 2D and Figure S16). Subcluster 2 markers showed a trend towards poorer overall survival in the high strata (p=0.057; Figure 2D), but did not reach the significance threshold of p<0.05. Patients in the high subcluster 3 signature group had significantly better overall survival compared to the low signature group (p<0.05; Figure 2D).

**Figure 2.**
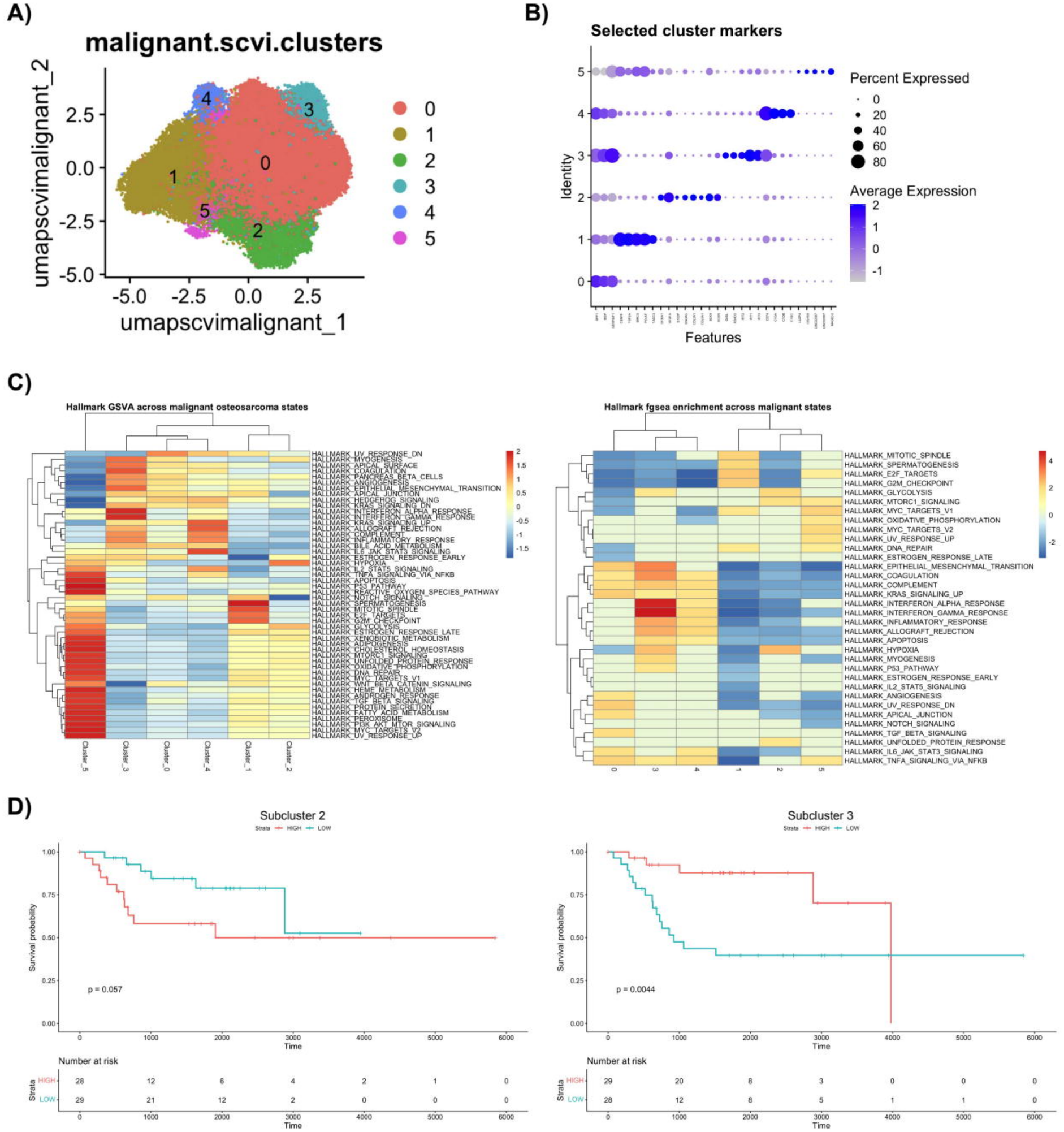
Transcriptional and pathway characterization of malignant cell subclusters. **(A)** UMAP visualization of malignant cells colored by scVI-derived subclusters. **(B)** Dot plot showing expression of selected subcluster marker genes. **(C)** Hallmark pathway activity across malignant subclusters assessed by GSVA and fgsea. **(D)** Kaplan-Meier overall survival analysis in bulk RNA-seq cohort using marker genes of Subcluster 2 (chondroblastic phenotype) and Subcluster 3 (interferon signaling enriched).

### 3.3. Altered inferred cell-cell communication between primary and lung metastatic osteosarcoma

CellChat was utilized to assess the differences in the inferred intercellular communication between primary and lung metastatic OS. Metastatic OS exhibited a greater number of inferred interactions and stronger interaction strength compared to primary OS (Figure 3A). Furthermore, differential interaction analysis revealed that the interactions were not uniform across the various cell types, with varying sender and receiver relationships (Figure 3B). Signaling patterns of pathways differed between primary and metastatic OS, suggesting intercellular communication remodeling (Figure 3C).

**Figure 3.**
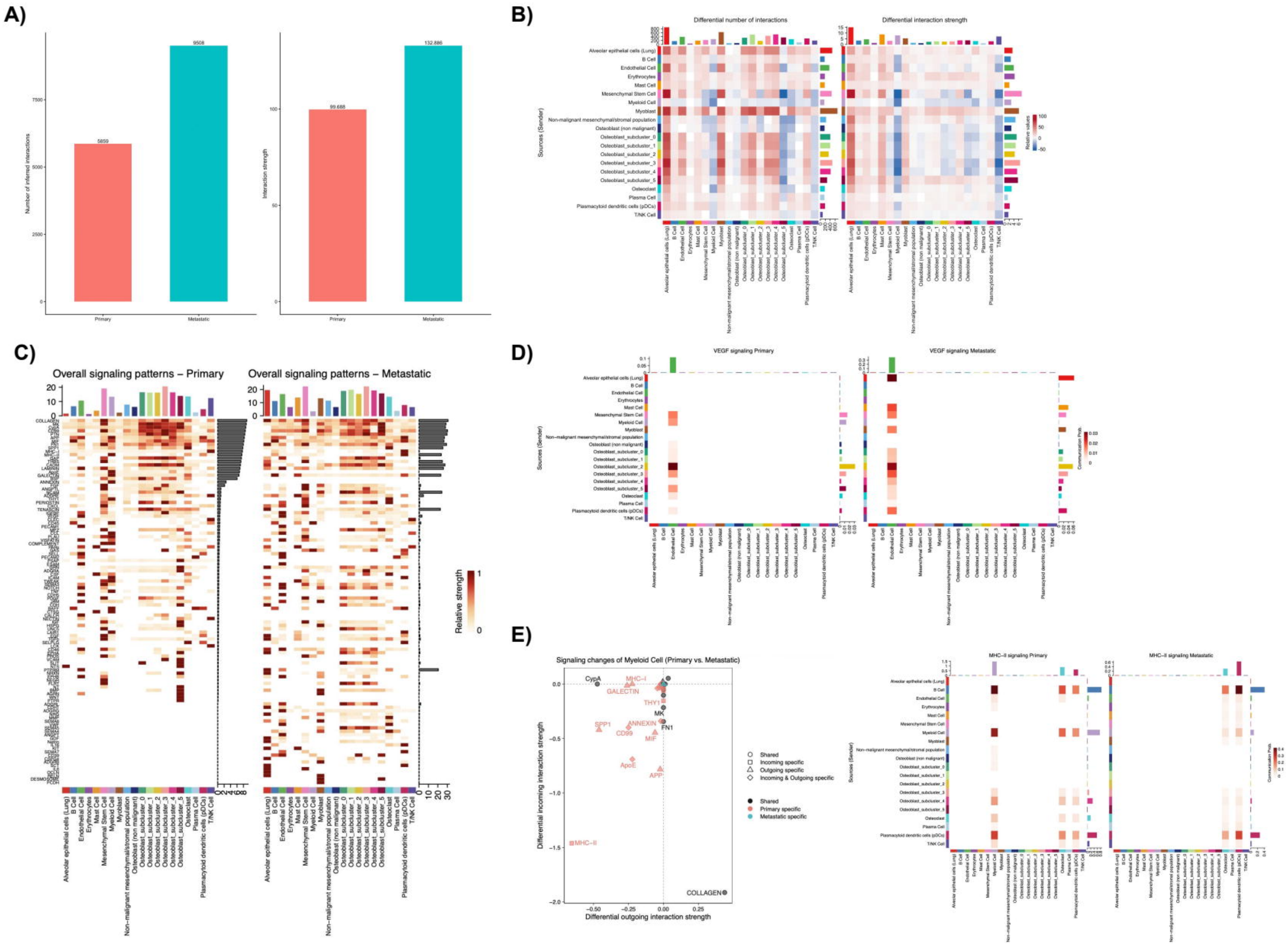
Intercellular communication analysis between primary and metastatic osteosarcoma. **(A)** Comparison of total number and overall strength of inferred cellular interactions in primary and lung metastatic OS. (**B)** Differential interaction analysis of number and strength of inferred interactions between cell types across OS sites. **(C)** Overall signaling patterns of pathway communication across cell types. **(D)** VEGF incoming and outgoing signaling patterns between OS sites. **(E)** MHC-II showing largest signaling changes across myeloid cells, and differential incoming and outgoing signaling of MHC-II pathway.

Vascular endothelial growth factor (VEGF) signaling was examined as a pathway associated with the chondroblastic subcluster 2 (hypoxia-enriched) and showed changes in communication probability of endothelial cells between OS sites (Figure 3D). Interestingly, the strongest signals in the VEGF signaling pathways for metastatic samples were from the identified population of lung alveolar epithelial cells, a population not found in primary tumor sites (Figure 3D). Myeloid cells demonstrated one of the largest reductions of incoming interaction strength between OS sites and was therefore further examined (Figure S13). Among the pathways involving myeloid cells, MHC-II had the largest decrease in incoming interaction strength, with MHC-II signaling involving myeloid cells detected in primary but not metastatic OS (Figure 3E). These findings indicate differences in inferred intercellular communication between primary and lung metastatic OS.

### 3.4. Spatial transcriptomics reveals that malignant osteoblast subtypes form distinct neighborhoods

An external OS spatial transcriptomics dataset was profiled to determine the spatial heterogeneity and localization of the identified malignant subtypes. The samples were processed using the Visium platform, which profiles spots of 55 micrometer diameter. Cell2Location reference-based deconvolution was performed to identify cell type specific abundance at each of the spots, using our integrated scRNA-seq cohort and cell type annotations as a reference. Consistent with the interpatient heterogeneity of OS, each sample demonstrated varying proportions of subtype abundance (Figure 4A). Spatial plots of cell type abundance demonstrate that each malignant subtype occupies distinct spatial regions (Figures 4B-E). Notably, deconvolution analysis identified a chondroblastic tumor core region (subcluster 2) in MR15 (Figure 4B), consistent with the original pathological annotations [28].

**Figure 4.**
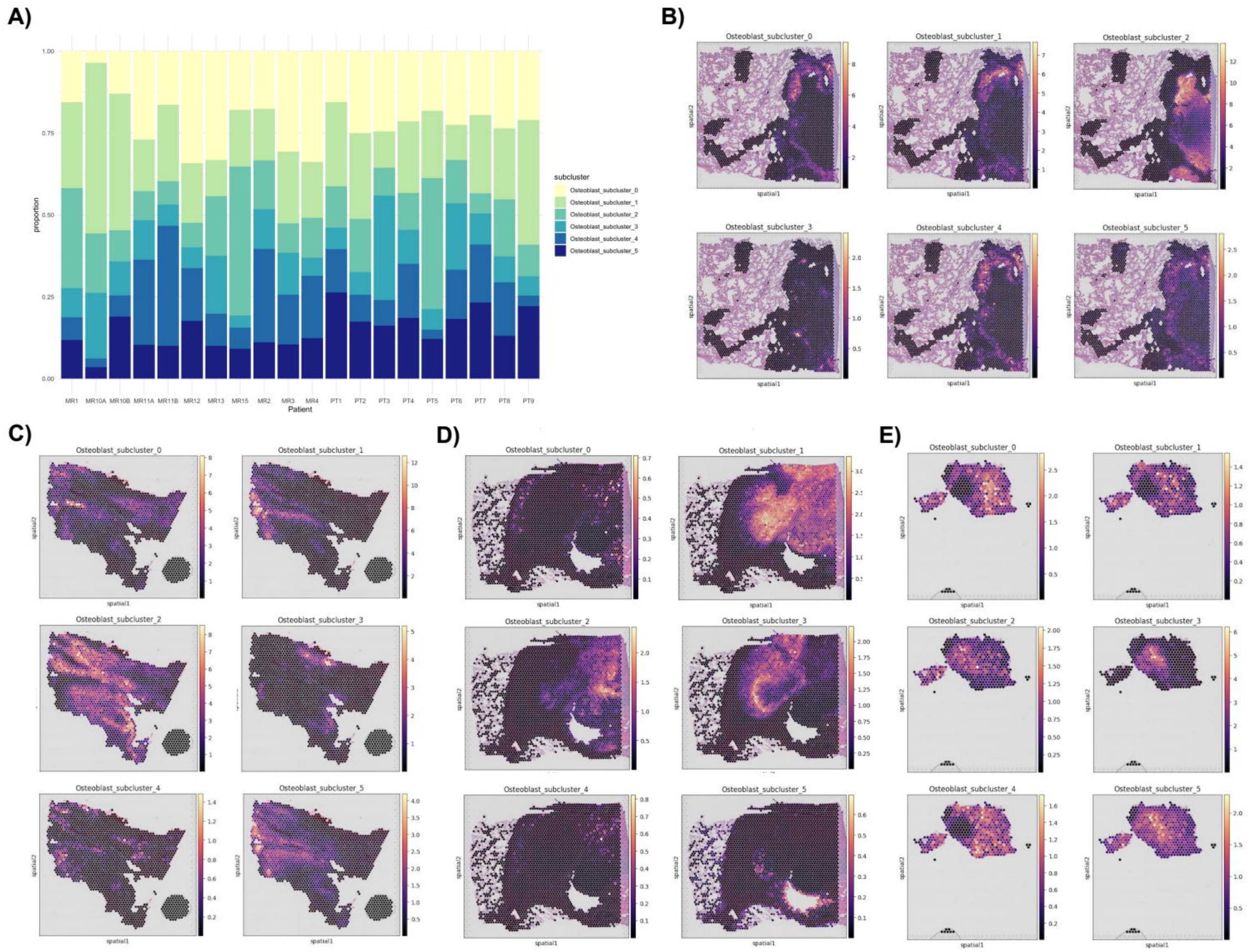
Spatial transcriptomics reveals that malignant osteoblast subtypes are heterogeneous across patients and form distinct localized neighborhoods. **(A)** Relative abundance of OS subclusters across ST samples. **(B)** Spatial distribution of malignant subclusters in a representative sample. **(C-E)** Samples illustrating spatially heterogeneous and distinct neighborhoods, including regions enriched for specific malignant states.

### 3.5. Colocalization analysis supports scRNA-seq derived signatures for osteoblast subtypes

To investigate the enrichment of pathways found to be associated with each malignant osteoblast subtype, we performed spatial colocalization analysis using Lee’s L statistic, which quantifies bivariate spatial association between two continuous variables. Samples with a strong population of subtype2 cells demonstrated visual concordance with hypoxia and VEGF expression, with significant positive Lee’s L (Figure 5A). Subtype0 demonstrated modest visual and quantitative concordance with SPP1 expression (Figure 5B). In sample PT3, which has the highest proportion of subtype3 cells out of all the samples, PT3 demonstrated concordance with an EMT signature, corresponding with the pathway enrichment analysis from the scRNA-seq cohort.

**Figure 5.**
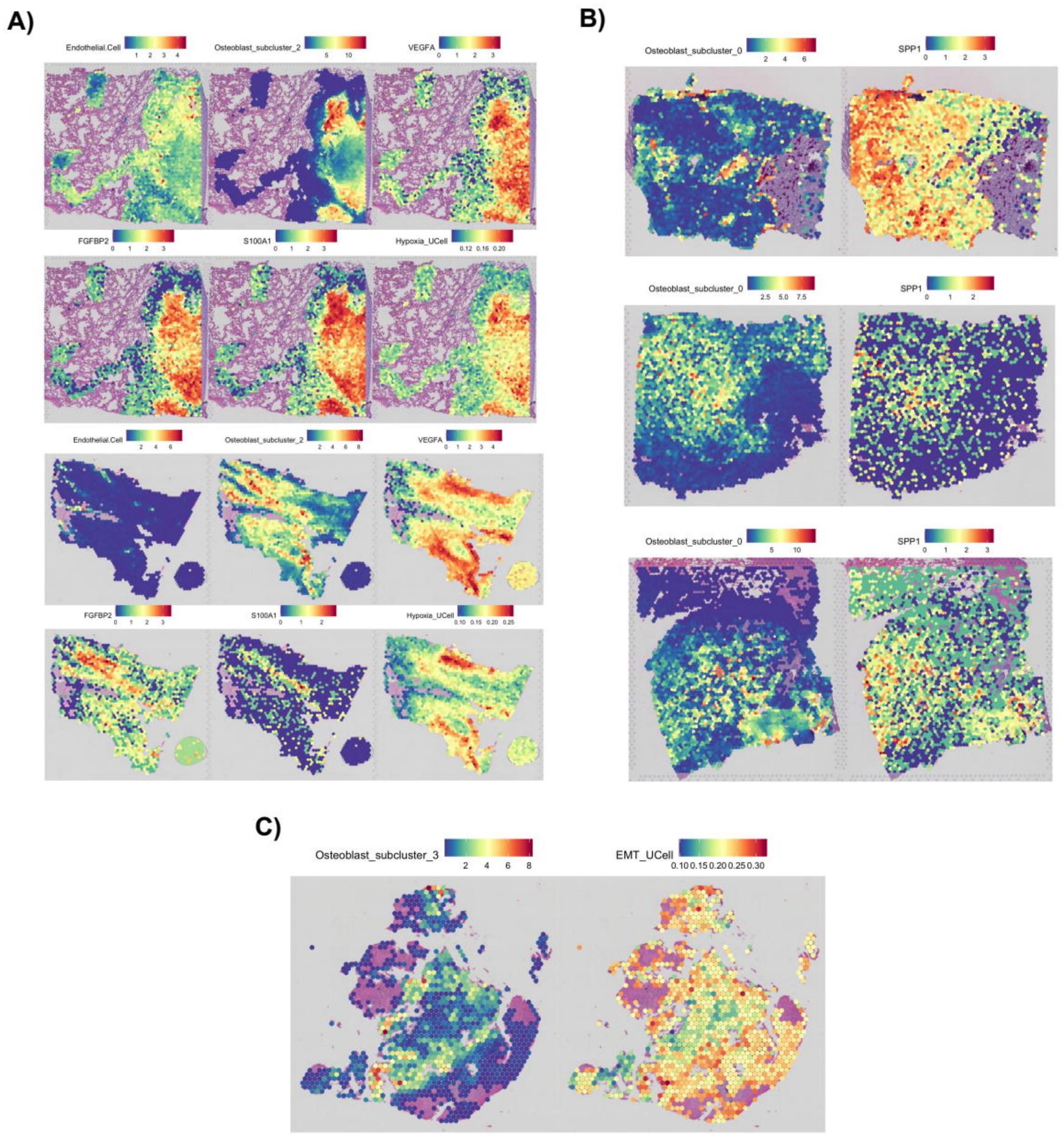
Spatial transcriptomics demonstrates concordance with integrated scRNAseq profiling of osteoblast subtypes. **(A)** Subcluster2 exhibits spatial colocalization with VEGFA (PT15: Lee’s L = 0.667037, p ≤ 0.001; P5: Lee’s L = 0.140525, p ≤ 0.001), Hallmark Hypoxia UCell score (PT15: Lee’s L = 0.7335299, p ≤ 0.001; Pt: Lee’s L = 0.147899, p ≤ 0.001), suggesting localization at the oxygen deprived tumor core. **(B)** Subcluster0 exhibits spatial colocalization with SPP1 (MR12: Lee’s L = 0.318315, p ≤ 0.001; MR3: Lee’s L = 0.246321, p ≤ 0.001; MR4: Lee’s L = 0.2107, p ≤ 0.001). **(C)** Subcluster 3 exhibits spatial colocalization with Hallmark EMT UCell score (PT3: Lee’s L = 0.140666, p ≤ 0.001).

### 3.6. Independent scRNA-seq validation reproduces malignant transcriptional states

An independent scRNA-seq cohort was used to assess the reproducibility of the identified malignant states from the discovery cohort. Malignant cells from the validation cohort were evaluated using both Seurat reference mapping and independent clustering (Figure 6A). First, reference mapping transferred the malignant subcluster identities from the discovery cohort onto cells in the validation cohort based on transcriptional similarities (Figure 6B). Validation subcluster 5 contained a limited number of mapped cells, thus was excluded from the following analyses. The median prediction score was 0.873, with an interquartile range of 0.746-0.954 (Figure 6C). Cluster marker gene expression of the validation cohort showed state associated expression patterns (Figure 6D). Marker genes selected from the validation cohort aligned with top genes in the discovery cohort, although subcluster 0 had weaker marker gene specificity.

**Figure 6.**
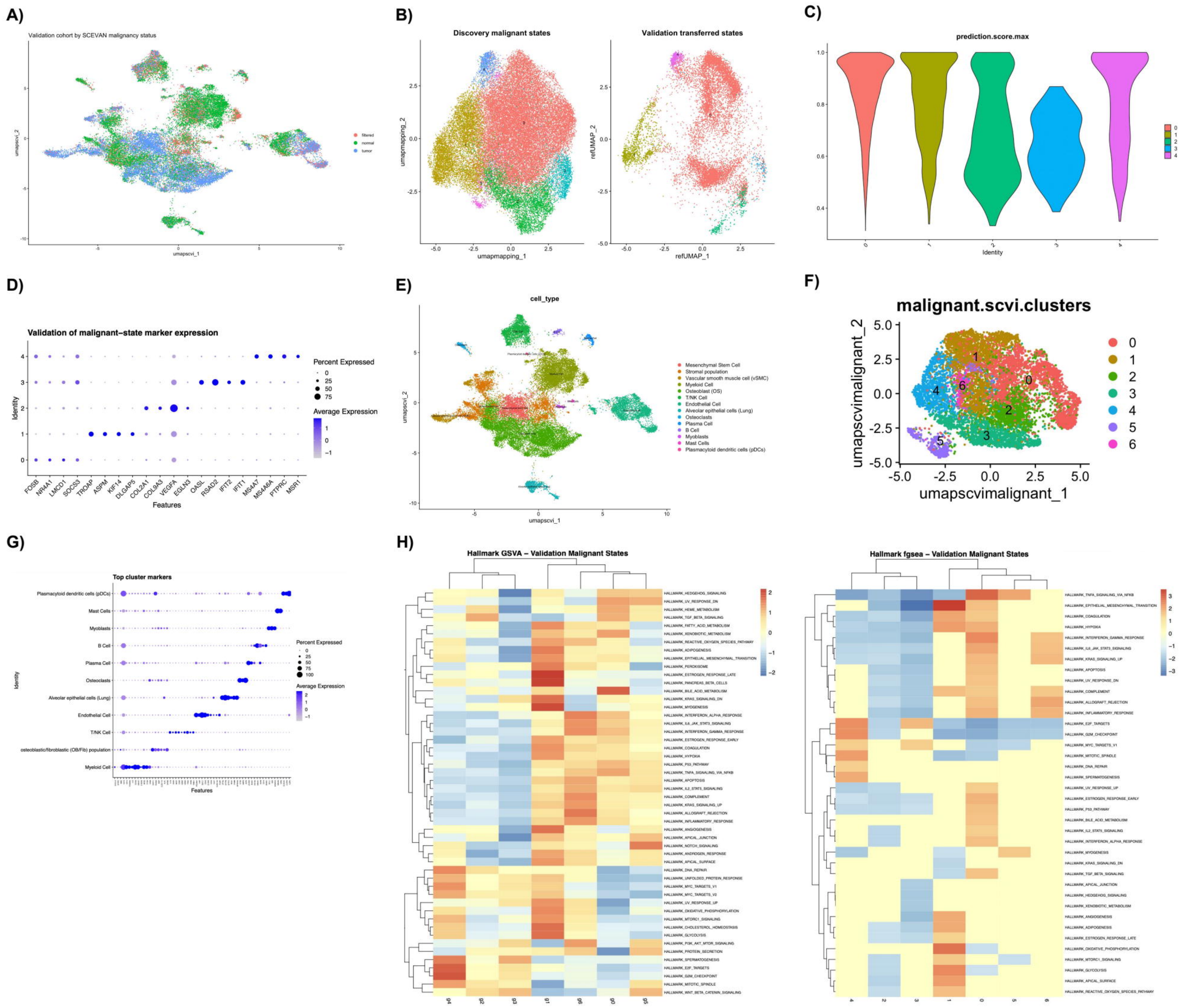
Independent scRNA-seq validation reproduces malignant OS states. (A-D) Reference mapping and label transfer of malignant cells from the validation cohort. UMAP of the validation cohort showing **(A)** SCEVAN-inferred cells. **(B)** UMAPs of the discovery malignant subclusters and validation malignant cells with transferred subcluster profiles. **(C)** Distribution of label transfer prediction scores across malignant states. **(D)** Dot plot showing expression of top discovery cohort subcluster makers genes in mapped validation cells. (E-H) Unsupervised analysis of validation cohort. **(E)** UMAP of integrated validation cells colored by annotated cell type. **(F)** UMAP of validation cells following scVI integration and unsupervised clustering. **(G)** Dot plot showing marker gene expression across annotated cell types. **(H)** Hallmark pathway activity across independently derived subclusters assessed by GSVA and fgsea.

Second, validation malignant cells were also integrated and clustered unsupervised to assess whether similar transcriptional states could be identified without transferred labels. Cells were preprocessed, integrated, and annotated using the same workflow as with the discovery cohort (Figure 6E and Figure S14). Malignant osteoblast/fibroblastic cells were extracted and reclustered, resulting in 7 subclusters (Figure 6F). GSVA and fgsea of these derived clusters identified pathways consistent with those observed in the discovery cohort (Figure 6G-H). Specifically, validation subcluster 4 demonstrated GSVA enrichment for proliferative programs, similar to subcluster 1 of the discovery cohort. Validation subcluster 6 showed enrichment of interferon signaling pathways, consistent with discovery subcluster 3. These pathway similarities support the reproducibility of several malignant transcriptional states across cohorts.

## 4. Discussion

Across multiple human OS cohorts, we identified recurrent malignant states that were represented across both primary and lung metastatic OS. These states had distinct marker genes and pathway activity, and were supported by spatial and scRNA-seq validation. Despite conservation of malignant states, primary and metastatic OS differed in inferred cell-cell communication, including changes in VEGF and MHC-II signaling. These results suggest that lung metastasis may be associated with remodeling of the intercellular interactions surrounding recurrent malignant states, rather than the development of a unique metastasis-specific state.

Recent single-cell and spatial studies have highlighted aspects of OS progression, with individual studies reporting preservation of malignant transcriptional heterogeneity across bone and lung colonization, enrichment of specific metastatic malignant populations, and remodeling of endothelial and immune cellular populations at metastatic sites [4,6,9,10]. A recent cross-species analysis further demonstrated conservation of OS transcriptional states across human, canine, PDX, and mouse models and identified extracellular matrix signaling, such as tumor-derived fibronectin [11]. In contrast, our study investigated whether recurrent malignant states are reproducible across multiple independent human cohorts, with validation using scRNA-seq and ST. This approach enabled us to assess the reliability of these states across datasets while also identifying differences in inferred cellular communication associated with lung metastatic OS.

Shared malignant states across primary and lung metastatic OS align with prior evidence that transcriptional heterogeneity can be preserved across bone and lung colonizing tumors [4]. Exploratory inferred trajectory analysis similarly did not identify a metastasis-specific transcriptional trajectory (Figure S15), although pseudotime should not be interpreted as direct evidence of cell lineage.

Among the shared malignant states, subcluster 2 exhibited a chondroblastic subtype characterized by COL9A2, SOX9, and ACAN with enrichment of hypoxia and glycolysis pathways. Spatial colocalization with VEGFA and hallmark hypoxia scores further supported this subtype. A recent single-cell study similarly identified hypoxic malignant cell populations enriched within chondroblastic and osteoblastic subpopulations [29]. Subcluster 3 demonstrated an interferon signaling malignant population transcriptionally and spatially associated with EMT, which has been implicated in lung metastasis of OS [30]. Although interferon signaling has a canonical role in antiviral and immune signaling, it has been reported to facilitate OS aggression in certain tumor microenvironments. Many of the marker genes for subcluster 3, including IFIT1, IFIT3, and OAS1, overlapped with genes reported in the interferon-related DNA damage resistant signature (IRDS), which is associated with resistance to DNA damaging chemotherapy and radiotherapy [31].

The survival associations of these subclusters should be interpreted with caution. Subcluster 2 signatures showed a trend towards poorer overall survival, while subcluster 3 signatures were associated with improved overall survival. As bulk RNA-seq technology is unable to deconvolute cell type-specific signaling and alternate consequences, the favorable subcluster 3 survival association may partly reflect interferon signaling as a marker of immune infiltration, which is predictive of better prognosis. Further work is required to determine whether interferon signaling in malignant osteoblasts may lead to downstream phenotypic changes such as EMT or interferon DNA damage resistance.

Despite the preservation of recurrent malignant transcriptional states, inferred cellular communication differed between primary and metastatic OS. Myeloid cells showed decreased incoming interaction strength and reduction of detectable MHC-II signaling in lung metastatic OS. A previous study has demonstrated that osteosarcoma-cell-derived extracellular vesicles signaling can promote influx of granulocytic myeloid-derived suppressor cells into the lung during premetastatic niche formation [32]. VEGF signaling also differed, with the strongest signals involving lung alveolar epithelial cells. Because alveolar epithelial cells are specific to the lung microenvironment, this finding may reflect site-specific communication within the metastatic lung. This is consistent with past literature implicating vascular signaling and the lung microenvironment in OS metastasis [33-34]. These findings suggest that lung metastasis may be associated with changes in vascular and immune signaling, however, the significance of the inferred pathway interactions requires experimental validation.

The malignant states identified by scRNA-seq were supported across independent datasets. ST showed localized distributions of malignant states and concordance between malignant state abundance and their corresponding transcriptional features, including subcluster 2 with hypoxia and VEGFA, subcluster 0 with SPP1, and subcluster 3 with EMT. The spatial transcriptomics cohort had recently been shown to have inter- and intra-tumor heterogeneity across primary OS and local or metastatic relapses [28]. Additionally, the malignant states were reproduced in an independent scRNA-seq validation cohort through both reference mapping and unsupervised clustering. The consistency observed across these analyses strengthens the evidence that the identified malignant states are reproducible across cohorts.

This study has several limitations. The integration of multiple independent datasets may introduce technical and clinical heterogeneity across cohorts, although reproducibility was assessed using independent scRNA-seq and spatial datasets. Inferred intercellular communication analyses do not establish causal signaling relationships, and some site-associated differences may reflect site-specific cellular composition. In addition, the validation scRNA-seq cohort was small and spatial deconvolution does not provide single-cell resolution. Further studies will be needed to determine how these shared malignant states and their surrounding microenvironment contribute to lung metastatic progression.

By validating recurrent malignant states across independent human scRNA-seq and spatial cohorts, our study adds evidence that the distinction between primary and lung metastatic OS may lie less in the emergence of a new malignant state and more in altered cellular interactions surrounding shared malignant states.

## CRediT authorship contribution statement

**Elizabeth Kim:** Data curation, Formal analysis, Investigation, Methodology, Software, Validation, Visualization, Writing - original draft. **Alfred Kao:** Data curation, Formal analysis, Investigation, Methodology, Software, Validation, Visualization, Writing - original draft. **Kypros J. Dereschuk:**. **Wei Tse Li:** Software, Writing - review and editing. **Daniel J. John:** Writing - review and editing. **Maarouf A. Saad:**. **Jessica Wang-Rodriguez:**. **Weg M. Ongkeko:** Conceptualization, Project administration, Resources, Supervision, Writing - review and editing.

## Code Availability

All scripts used for this study are publicly available in our github repository at https://github.com/alfalfacow/Integrated-Osteosarcoma-scRNA-seq-Spatial.

## Data availability statement

The scRNA-seq datasets used to assemble our osteosarcoma meta-atlas are available on the Gene Expression Omnibus (GEO) using the accession numbers GSE152048 (n=7 primary, n=2 lung metastasis), GSE162454 (n=6 primary), and GSE270231 (n=7 lung metastasis). External scRNA-seq validation data was obtained from GSE318840 (n=2 primary, n=2 lung metastasis). Bulk RNA-seq data for 88 osteosarcoma patients from the TARGET (Therapeutically Applicable Research to Generate Effective Treatments) study was obtained from the UCSC Xena Browser (https://xenabrowser.net/datapages/), and the corresponding clinical data used for survival analysis was accessed from the NCI Genomic Data Commons (GDC) Data Portal (https://portal.gdc.cancer.gov/). The spatial transcriptomics validation cohort was obtained from GSE293065 (n=9 primary, n=12 lung metastasis). Data generated from downstream analyses supporting the findings of this study are available within the article and supplementary files.

## Declaration of generative AI use

During the preparation of this work, the authors used ChatGPT to improve language and clarity of the manuscript. The authors reviewed and edited the output as needed and take full responsibility for the content of the published article.

## References

1. J.A. Lee, J. Lim, H.Y. Jin, M. Park, H.J. Park, J.W. Park, et al., Osteosarcoma in Adolescents and Young Adults, Cells. 10 (2021) 2684. 10.3390/cells10102684.

2. A.M. Chiesa, P. Spinnato, M. Miceli, G. Facchini, Radiologic Assessment of Osteosarcoma Lung Metastases: State of the Art and Recent Advances, Cells. 10 (2021) 553. 10.3390/cells10030553.

3. P. Dai, H. Zhou, Q. Lian, Z. Zhang, X. Jia, J. Ge, Risk factors for pulmonary metastases in osteosarcoma: a systematic review and meta-analysis, BMC Cancer. 26 (2026) 472 10.1186/s12885-026-15802-z.

4. S. Rajan, E.M. Franz, C.A. McAloney, T.A. Vetter, M. Cam, A.C. Gross, et al., Osteosarcoma tumors maintain intra-tumoral transcriptional heterogeneity during bone and lung colonization, BMC Biol. 21 (2023) 98. 10.1186/s12915-023-01593-3.

5. Y. Zhou, D. Yang, Q. Yang, X. Lv, W. Huang, Z. Zhou, et al., Single-cell RNA landscape of intratumoral heterogeneity and immunosuppressive microenvironment in advanced osteosarcoma, Nat Commun. 11 (2020) 6322. 10.1038/s41467-020-20059-6.

6. N.V. Khanh, T.T. Dung, H. Hai, N.T.Q. Sang, T.D. Thanh, D.M. Quang, et al., Single-cell fixed RNA profiling of the osteosarcoma clinical Spectrum identifies ADAMTS12 and RNASE1 as key drivers of the metastatic niche, J Bone Oncol. 59 (2026) 100781. 10.1016/j.jbo.2026.100781.

7. A.M. Taylor, J. Sheng, P.K.S. Ng, J.M. Harder, P. Kumar, J.Y. Ahn, et al., Immunosuppressive Tumor Microenvironment of Osteosarcoma, Cancers (Basel). 17 (2025) 2117. 10.3390/cancers17132117

8. X. Li, J. Liu, Y. Wang, J. Hu, Q. Wang, Molecular characterization of cell dynamics during osteosarcoma progression, Transl Oncol. 71 (2026) 102899. 10.1016/j.tranon.2026.102899.

9. H. Tang, Y. Cai, M. Yang, S. Tang, Q. Huang, H. Li, et al., Single-cell and spatial transcriptomics reveals the key role of MCAM+ tip-like endothelial cells in osteosarcoma metastasis, NPJ Precis Oncol. 9 (2025) 104. 10.1038/s41698-025-00896-8.

10. Y. Liu, M. He, H. Tang, T. Xie, Y. Lin, S. Liu, et al., Single-cell and spatial transcriptomics reveal metastasis mechanism and microenvironment remodeling of lymph node in osteosarcoma, BMC Med. 22 (2024) 200. 10.1186/s12916-024-03319-w.

11. Y. Budhathoki, M.V. Cannon, T.A. McEachron, A.G. Patel, M.J. Gust, J.F. Modiano, et al., Integrative Single-cell and Spatial Transcriptomic Analysis of Osteosarcoma Reveals Conserved and Distinct Ecosystems Across Sites and Species, bioRxiv [Preprint]. (2026). 10.64898/2026.01.13.698472.

12. A. Butler, P. Hoffman, P. Smibert, E. Papalexi, R. Satija, Integrating single-cell transcriptomic data across different conditions, technologies, and species, Nat Biotechnol. 36 (2018) 411–420. 10.1038/nbt.4096.

13. C.S. McGinnis, L.M. Murrow, Z.J. Gartner, DoubletFinder: Doublet Detection in Single-Cell RNA Sequencing Data Using Artificial Nearest Neighbors, Cell Syst. 8 (2019) 329–337. 10.1016/j.cels.2019.03.003.

14. A. De Falco, F. Caruso, X.D. Su, A. Iavarone, M. Ceccarelli, A variational algorithm to detect the clonal copy number substructure of tumors from scRNA-seq data, Nat Commun. 14 (2023) 1074. 10.1038/s41467-023-36790-9

15. F. Specque, A. Barré, M. Nikolski, D. Chalopin, SeuratIntegrate: an R package to facilitate the use of integration methods with Seurat, Bioinformatics. 41 (2025) btaf358. 10.1093/bioinformatics/btaf358.

16. R. Lopez, J. Regier, M.B. Cole, M.I. Jordan, N. Yosef, Deep generative modeling for single-cell transcriptomics, Nat Methods. 15 (2018) 1053–1058. 10.1038/s41592-018-0229-2.

17. S. Hänzelmann, R. Castelo, J. Guinney, GSVA: gene set variation analysis for microarray and RNA-seq data, BMC bioinformatics. 14 (2013) 7. 10.1186/1471-2105-14-7.

18. G. Korotkevich, V. Sukhov, N. Budin, B. Shpak, M.N. Artyomov, A. Sergushichev, et al., Fast gene set enrichment analysis, bioRxiv [preprint]. 10.1101/060012.

19. A. Liberzon, C. Birger, H. Thorvaldsdóttir, M. Ghandi, J.P. Mesirov, P. Tamayo, The Molecular Signatures Database (MSigDB) hallmark gene set collection, Cell Syst. 1 (2015) 417–425. 10.1016/j.cels.2015.12.004.

20. S. Jin, M.V. Plikus, Q. Nie, CellChat for systematic analysis of cell–cell communication from single-cell transcriptomics, Nat Protoc. 20 (2025) 180–219. 10.1038/s41596-024-01045-4.

21. J. Cao, M. Spielmann, X. Qiu, X. Huang, D.M. Ibrahim, A.J Hill, et al., The single-cell transcriptional landscape of mammalian organogenesis, Nature. 566 (2019) 496–502. 10.1038/s41586-019-0969-x.

22. Y. Liu, W. Feng, Y. Dai, M. Bao, Z. Yuan, M. He, et al., Single-Cell Transcriptomics Reveals the Complexity of the Tumor Microenvironment of Treatment-Naive Osteosarcoma, Front Oncol. 11 (2021) 709210. 10.3389/fonc.2021.709210.

23. J.B. Lian, G.S. Stein, Development of the osteoblast phenotype: molecular mechanisms mediating osteoblast growth and differentiation, Iowa Orthop J. 15 (1995) 118–140.

24. V. Kleshchevnikov, A. Shmatko, E. Dann, A. Aivazidis, H.W. King, T. Li, R. Elmentaite, et al., Cell2location maps fine-grained cell types in spatial transcriptomics, Nat Biotechnol. 40 (2022) 661–671. 10.1038/s41587-021-01139-4.

25. M. Andreatta, S.J. Carmona, UCell: Robust and scalable single-cell gene signature scoring. Computational and structural biotechnology journal. 19 (2021) 3796–3798. 10.1016/j.csbj.2021.06.043.

26. S.R. Herlofsen, A.M. Küchler, J.E. Melvik, J.E. Brinchmann, Chondrogenic differentiation of human bone marrow-derived mesenchymal stem cells in self-gelling alginate discs reveals novel chondrogenic signature gene clusters, Tissue Eng Part A. 17 (2011) 1003–13. 10.1089/ten.TEA.2010.0499.

27. Q. Li, J. Liang, B. Chen, Identification of CDCA8, DSN1 and BIRC5 in Regulating Cell Cycle and Apoptosis in Osteosarcoma Using Bioinformatics and Cell Biology, Technol Cancer Res Treat. 19 (2020) 1533033820965605. 10.1177/1533033820965605.

28. G. Moquin-Beaudry, M.E. Marques Da Costa, P. Khneisser, C. Thuilliez, B. Audinot, H. Zair, et al., Spatial transcriptomic atlas of aggressive osteosarcomas reveals shared immune landscape and targetable surface markers, Nat commun. 17 (2026) 8294. 10.1038/s41467-026-74603-x

29. S. Xie, W. Yu, R. Lin, S. Xin, Comprehensive investigation of hypoxia-associated genes and their predictive significance in osteosarcoma, Transl Oncol. 71 (2026) 102863. 10.1016/j.tranon.2026.102863.

30. F. Luo, K. Ando, Y. Takemura, T.H. Park, T. Yayama, S. Imai, Epithelial-Mesenchymal Transition in Osteosarcoma as a Key Driver of Pulmonary Metastasis, Cancers (Basel). 17 (2025) 2922. 10.3390/cancers17172922.

31. M. Padariya, A. Sznarkowska, S. Kote, M. Gómez-Herranz, S. Mikac, M. Pilch, et al., Functional Interfaces, Biological Pathways, and Regulations of Interferon-Related DNA Damage Resistance Signature (IRDS) Genes, Biomolecules. 11 (2021) 622. 10.3390/biom11050622.

32. C. Deng, Y. Xu, H. Chen, X. Zhu, L. Huang, Z. Chen, et al., Extracellular-vesicle-packaged S100A11 from osteosarcoma cells mediates lung premetastatic niche formation by recruiting gMDSCs, Cell Rep. 43 (2024)113751. 10.1016/j.celrep.2024.113751.

33. Z. Xia, W. Xu, H. Zhang, X. Ge, X. Yan, Y. Lian, L. Zhu, et al., Review of pre-metastatic niches induced by osteosarcoma-derived extracellular vesicles in lung metastasis: A potential opportunity for diagnosis and intervention, Biomed Pharmacother. 178 (2024) 117203. 10.1016/j.biopha.2024.117203.

34. M. Kaya, T. Wada, T. Akatsuka, S. Kawaguchi, S. Nagoya, M. Shindoh, et al., Vascular endothelial growth factor expression in untreated osteosarcoma is predictive of pulmonary metastasis and poor prognosis, Clin Cancer Res. 6 (2000) 572–577.

