## Supplemental Figures for "Recurrent Malignant States and Altered Intercellular Communication in Primary and Lung Metastatic Osteosarcoma"

### Slide 1
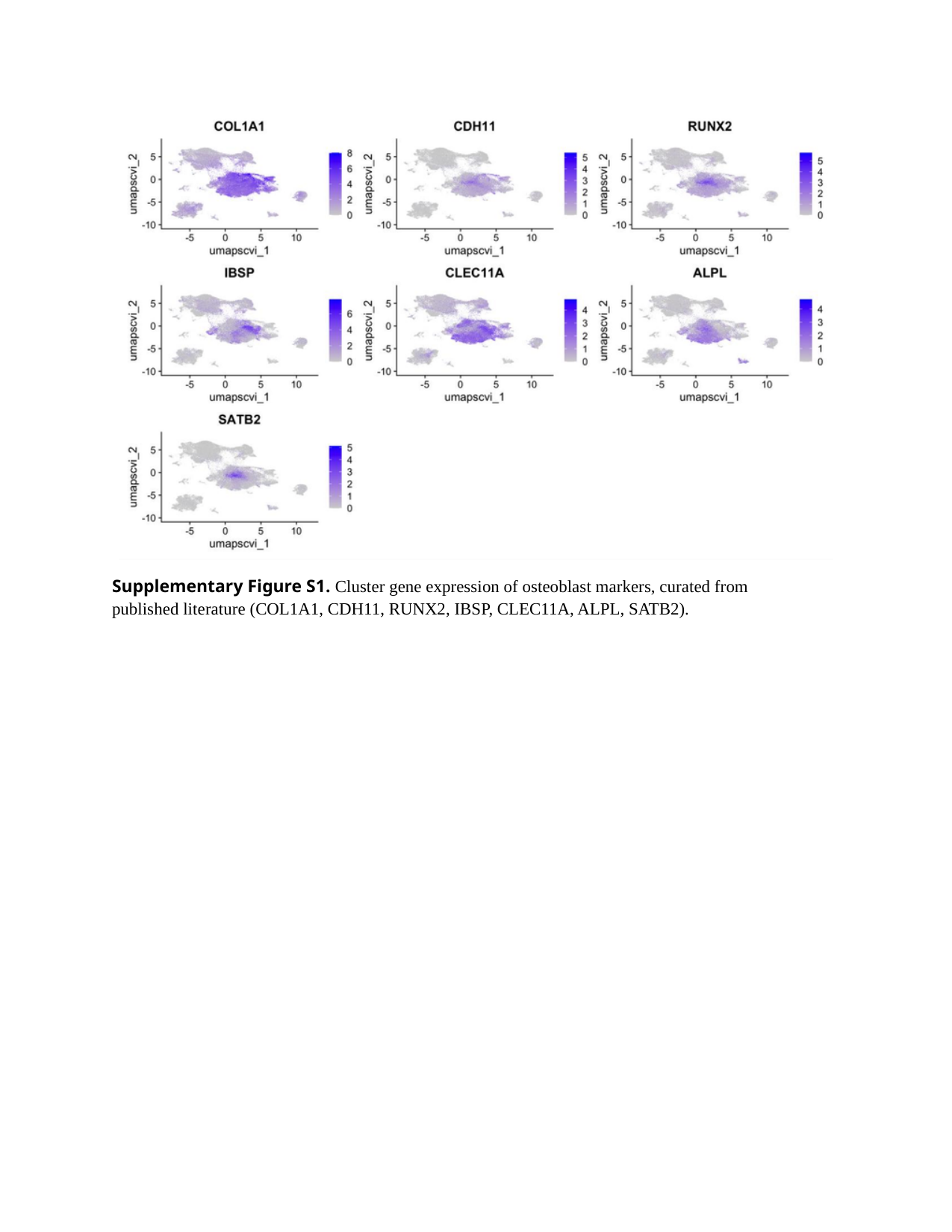

Supplementary Figure S1. Cluster gene expression of osteoblast markers, curated from published literature (COL1A1, CDH11, RUNX2, IBSP, CLEC11A, ALPL, SATB2).

### Slide 2
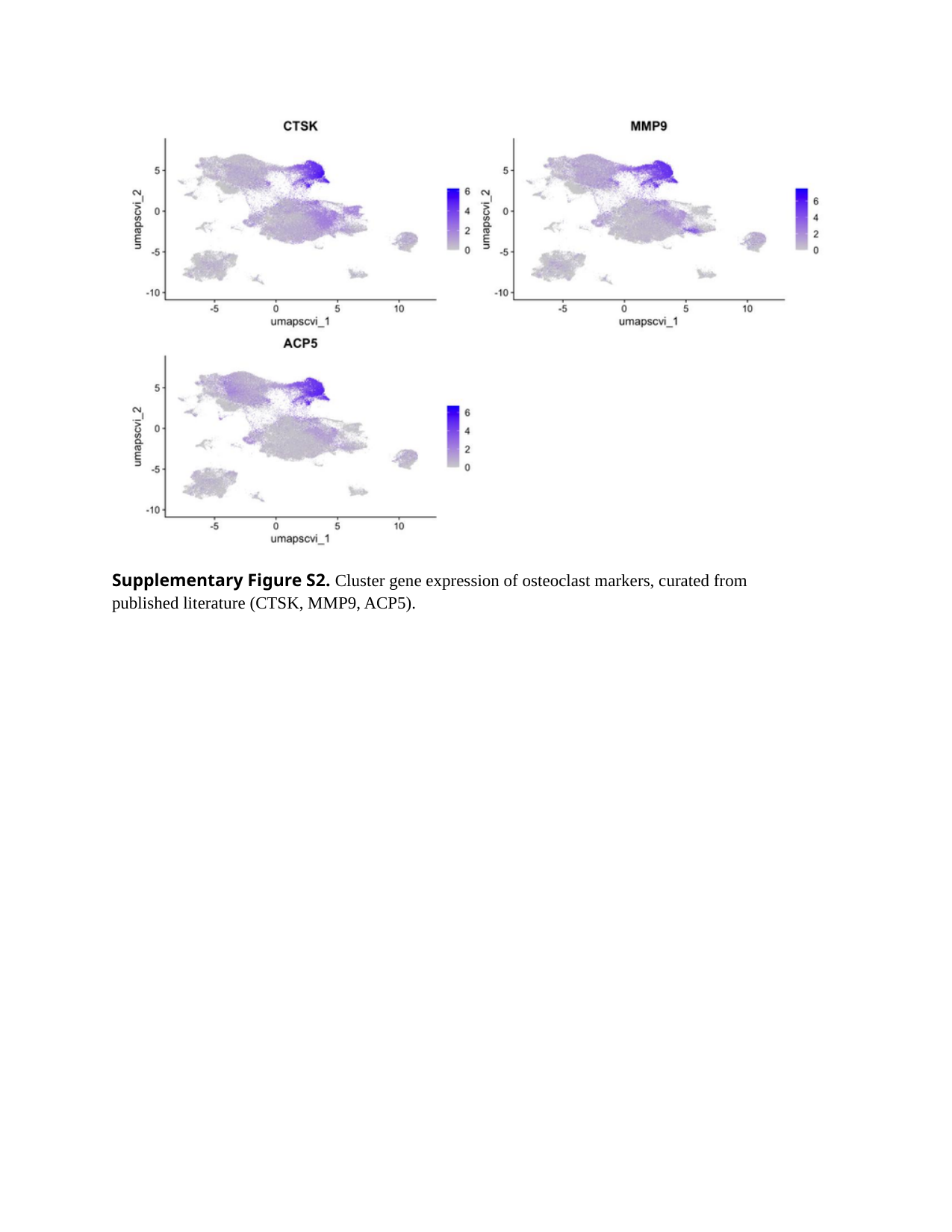

Supplementary Figure S2. Cluster gene expression of osteoclast markers, curated from published literature (CTSK, MMP9, ACP5).

### Slide 3
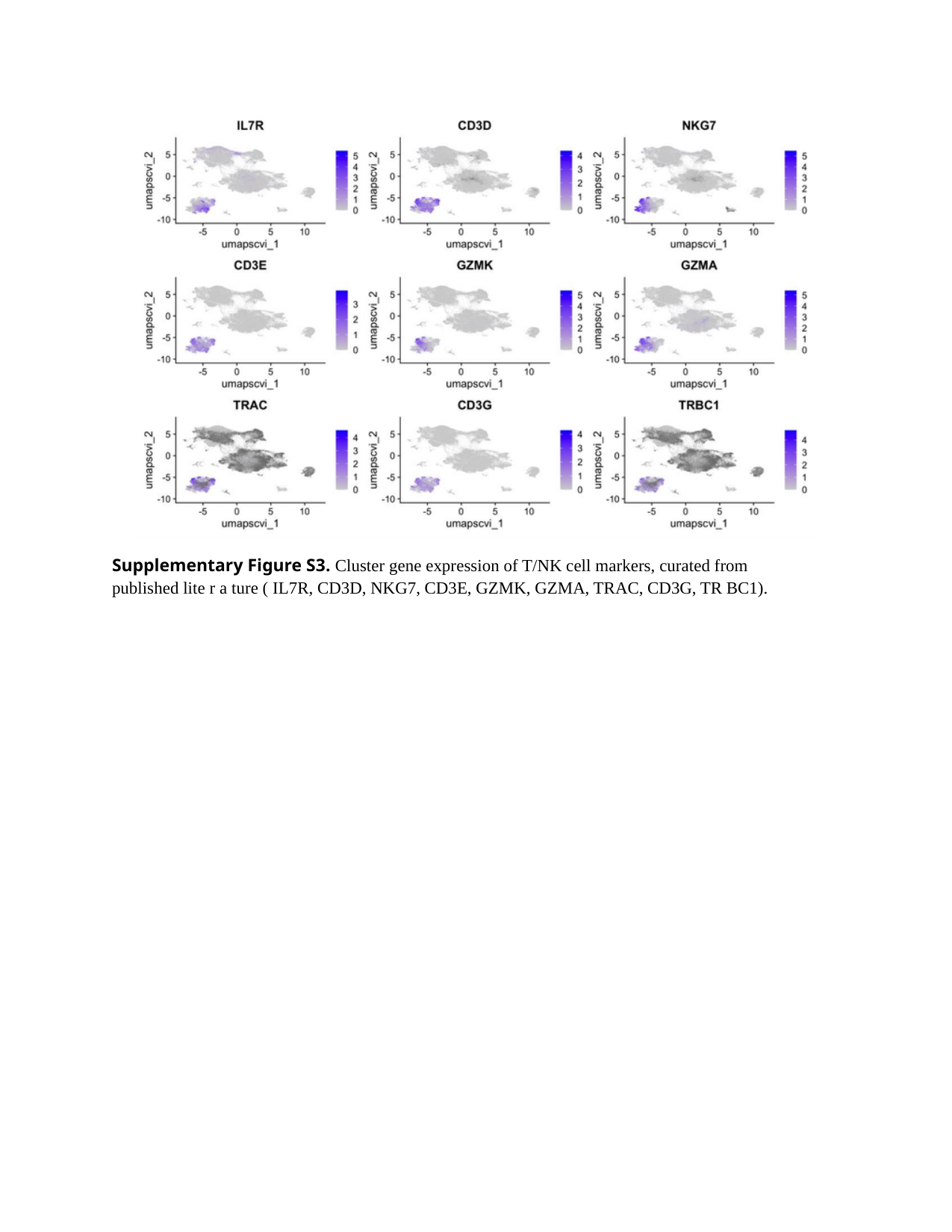

Supplementary Figure S3. Cluster gene expression of T/NK cell markers, curated from published lite r a ture ( IL7R, CD3D, NKG7, CD3E, GZMK, GZMA, TRAC, CD3G, TR BC1).

### Slide 4
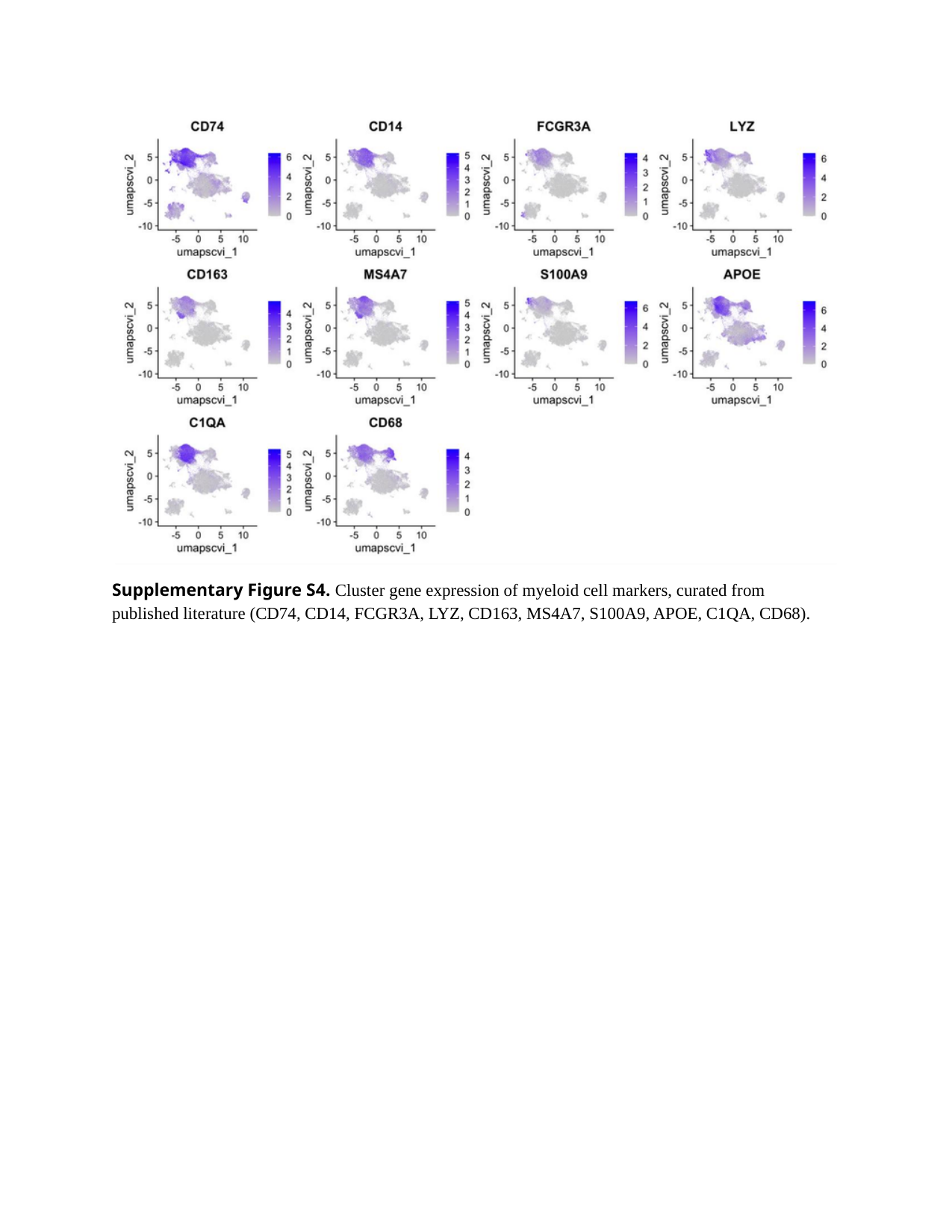

Supplementary Figure S4. Cluster gene expression of myeloid cell markers, curated from published literature (CD74, CD14, FCGR3A, LYZ, CD163, MS4A7, S100A9, APOE, C1QA, CD68).

### Slide 5
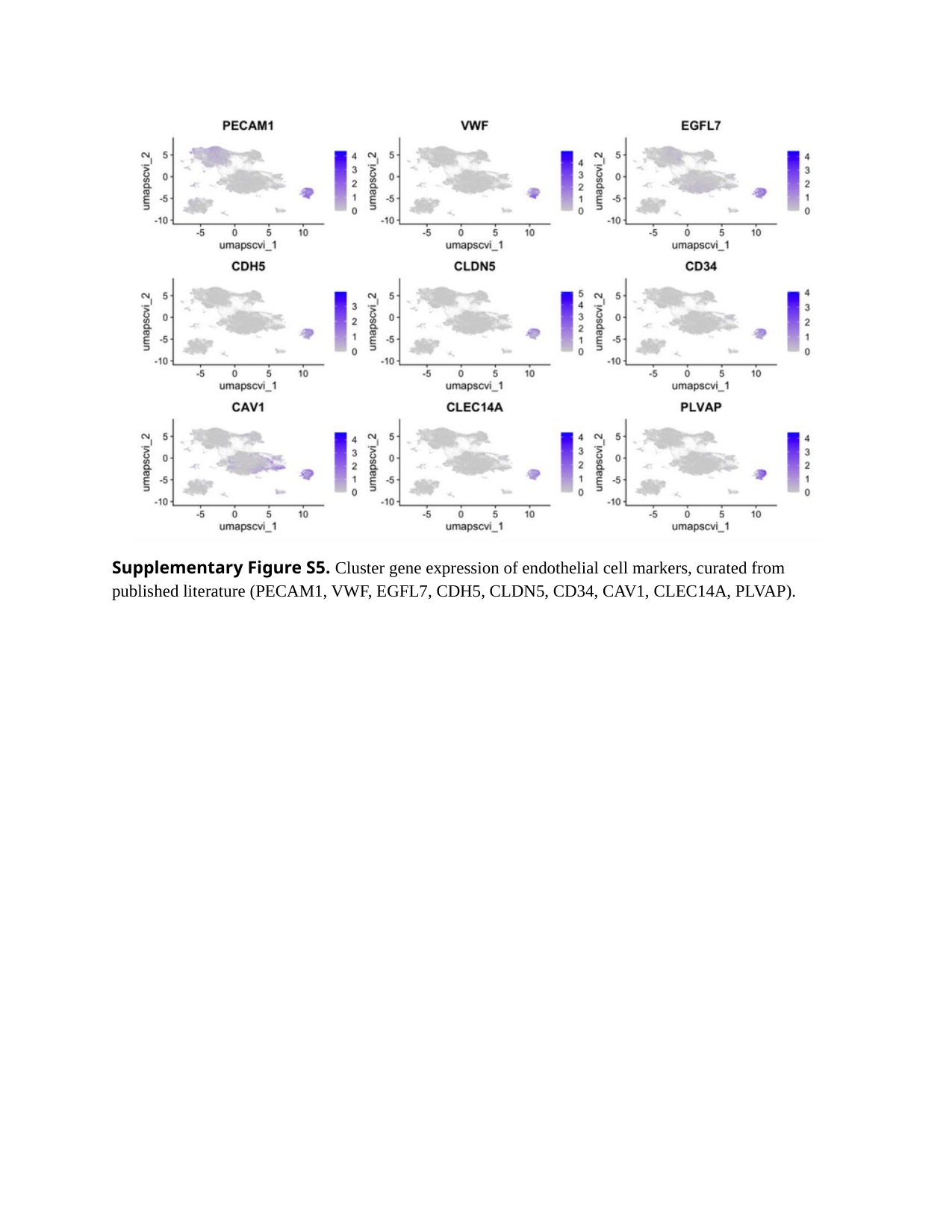

Supplementary Figure S5. Cluster gene expression of endothelial cell markers, curated from published literature (PECAM1, VWF, EGFL7, CDH5, CLDN5, CD34, CAV1, CLEC14A, PLVAP).

### Slide 6
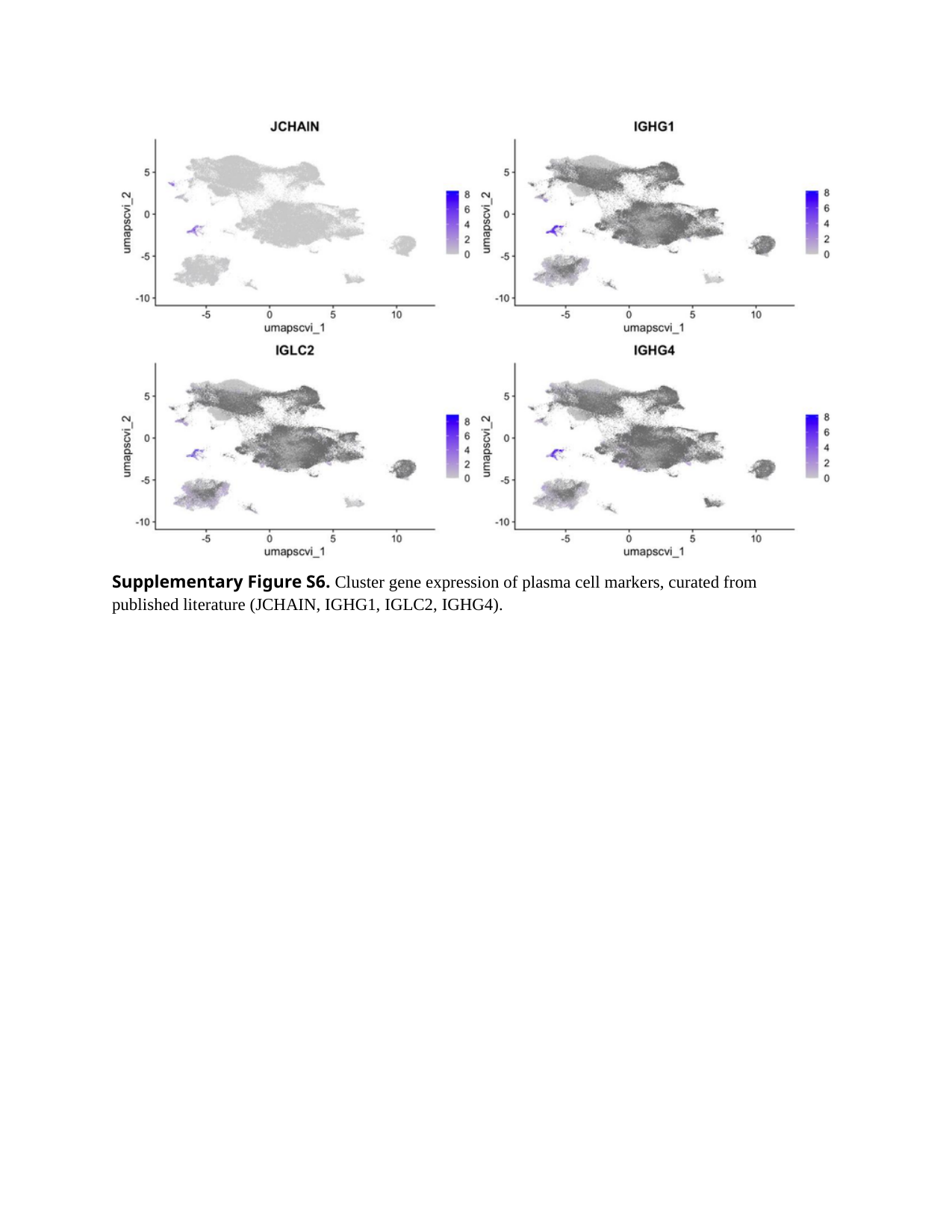

Supplementary Figure S6. Cluster gene expression of plasma cell markers, curated from published literature (JCHAIN, IGHG1, IGLC2, IGHG4).

### Slide 7
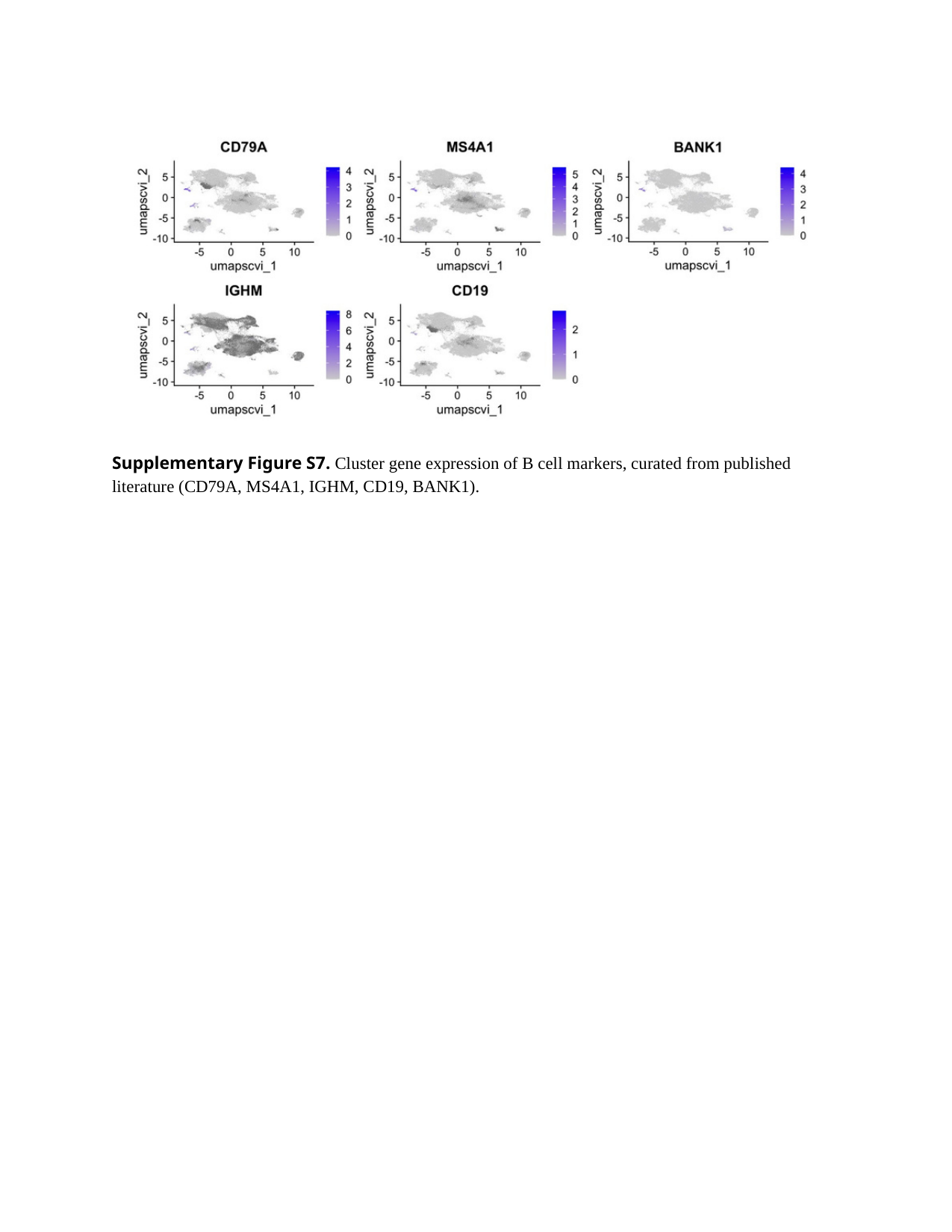

Supplementary Figure S7. Cluster gene expression of B cell markers, curated from published literature (CD79A, MS4A1, IGHM, CD19, BANK1).

### Slide 8
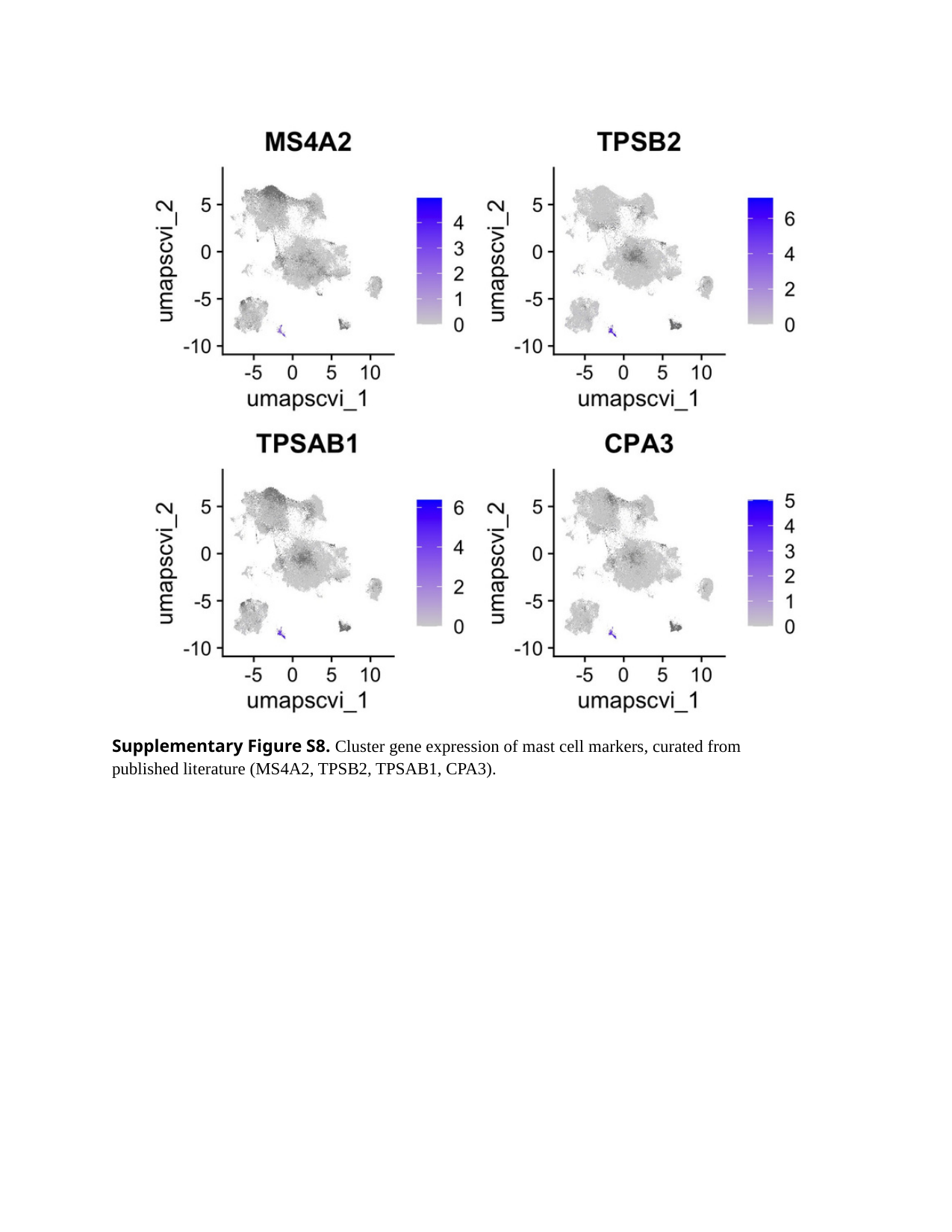

Supplementary Figure S8. Cluster gene expression of mast cell markers, curated from published literature (MS4A2, TPSB2, TPSAB1, CPA3).

### Slide 9
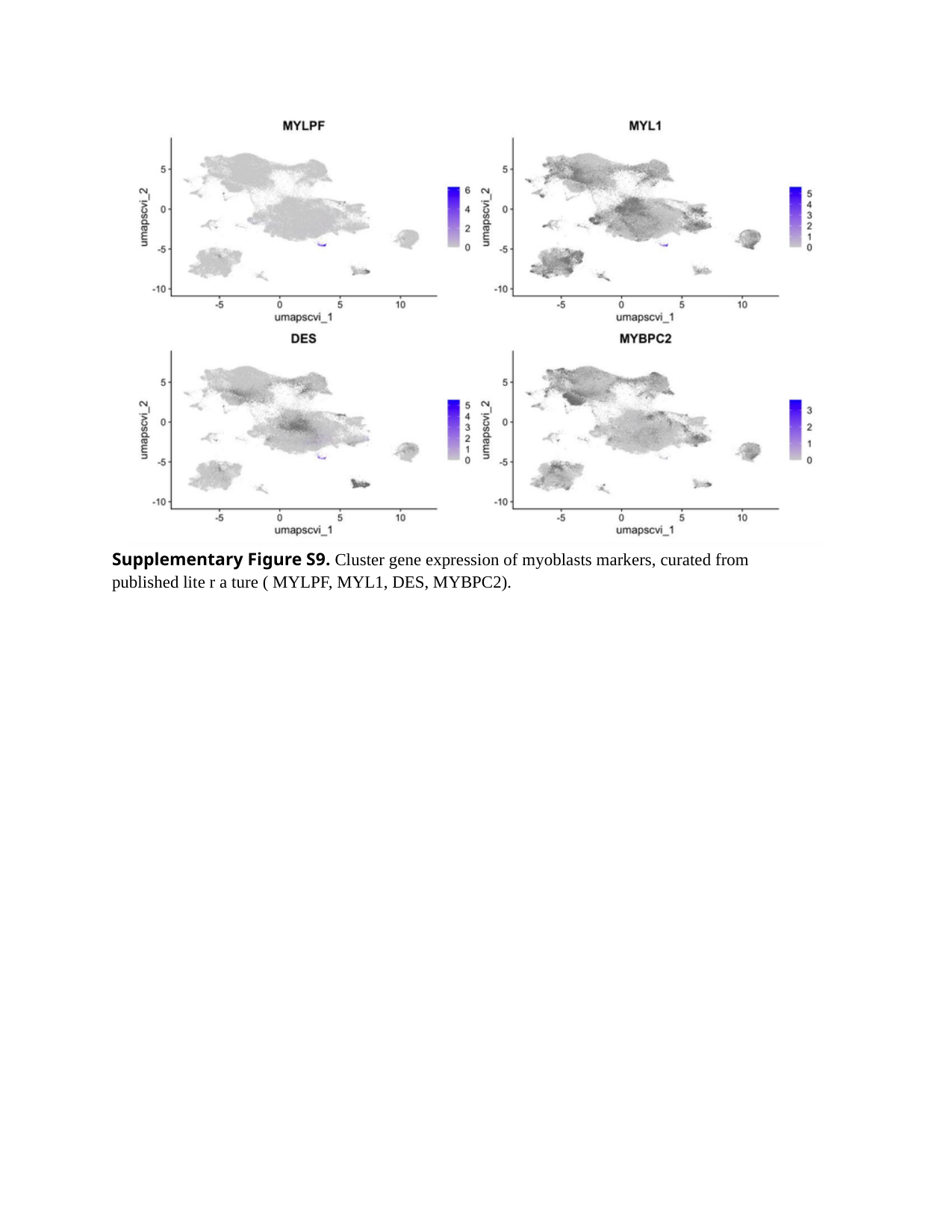

Supplementary Figure S9. Cluster gene expression of myoblasts markers, curated from published lite r a ture ( MYLPF, MYL1, DES, MYBPC2).

### Slide 10
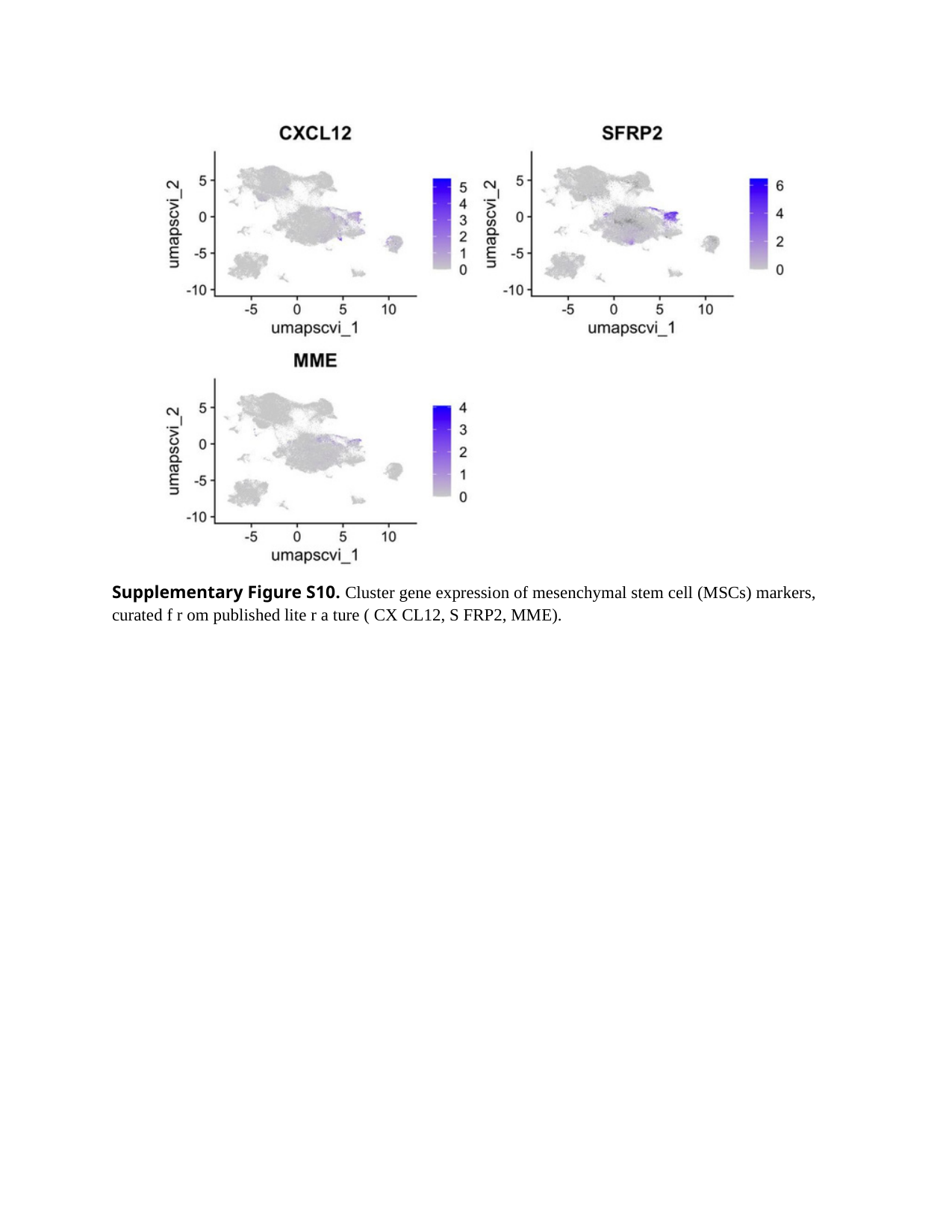

Supplementary Figure S10. Cluster gene expression of mesenchymal stem cell (MSCs) markers, curated f r om published lite r a ture ( CX CL12, S FRP2, MME).

### Slide 11
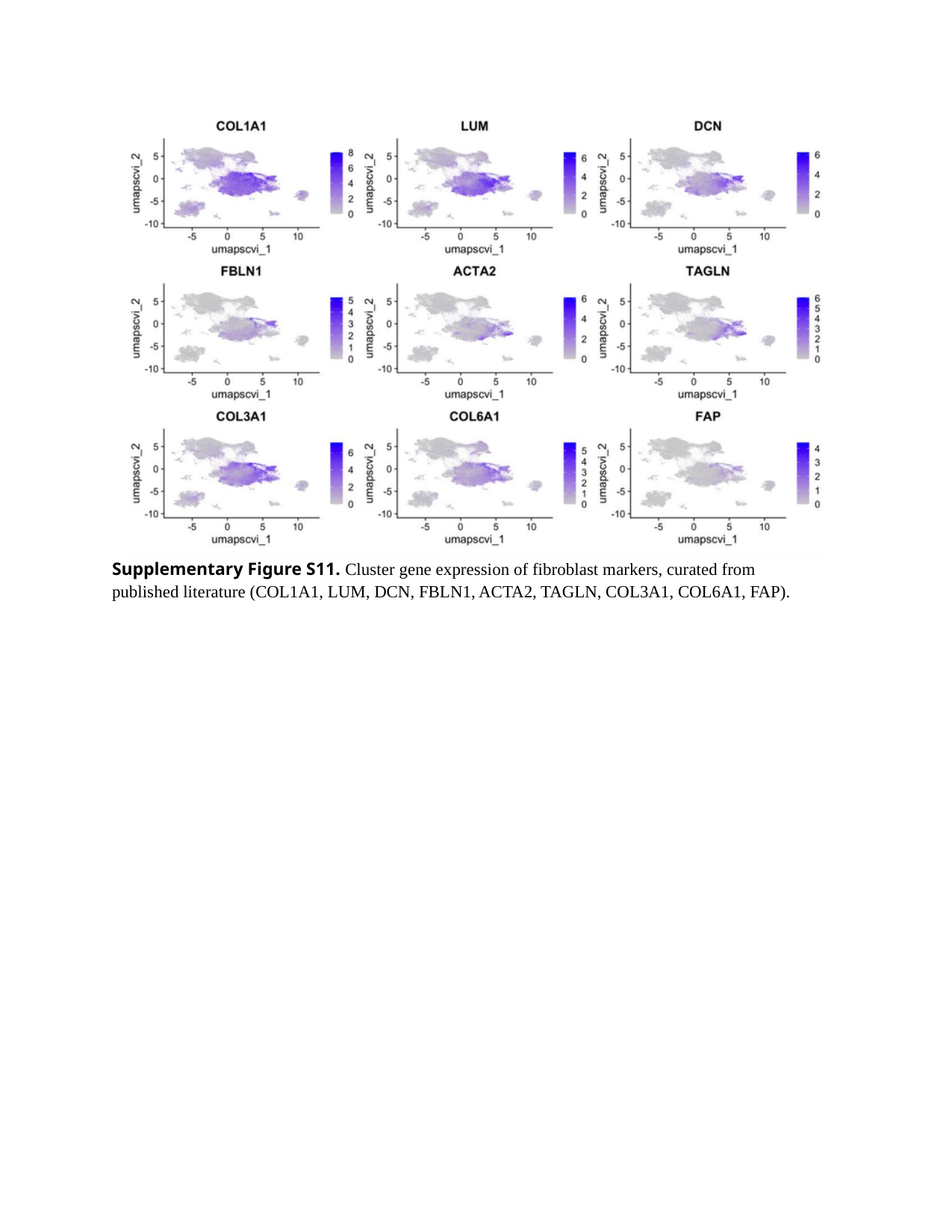

Supplementary Figure S11. Cluster gene expression of fibroblast markers, curated from published literature (COL1A1, LUM, DCN, FBLN1, ACTA2, TAGLN, COL3A1, COL6A1, FAP).

### Slide 12
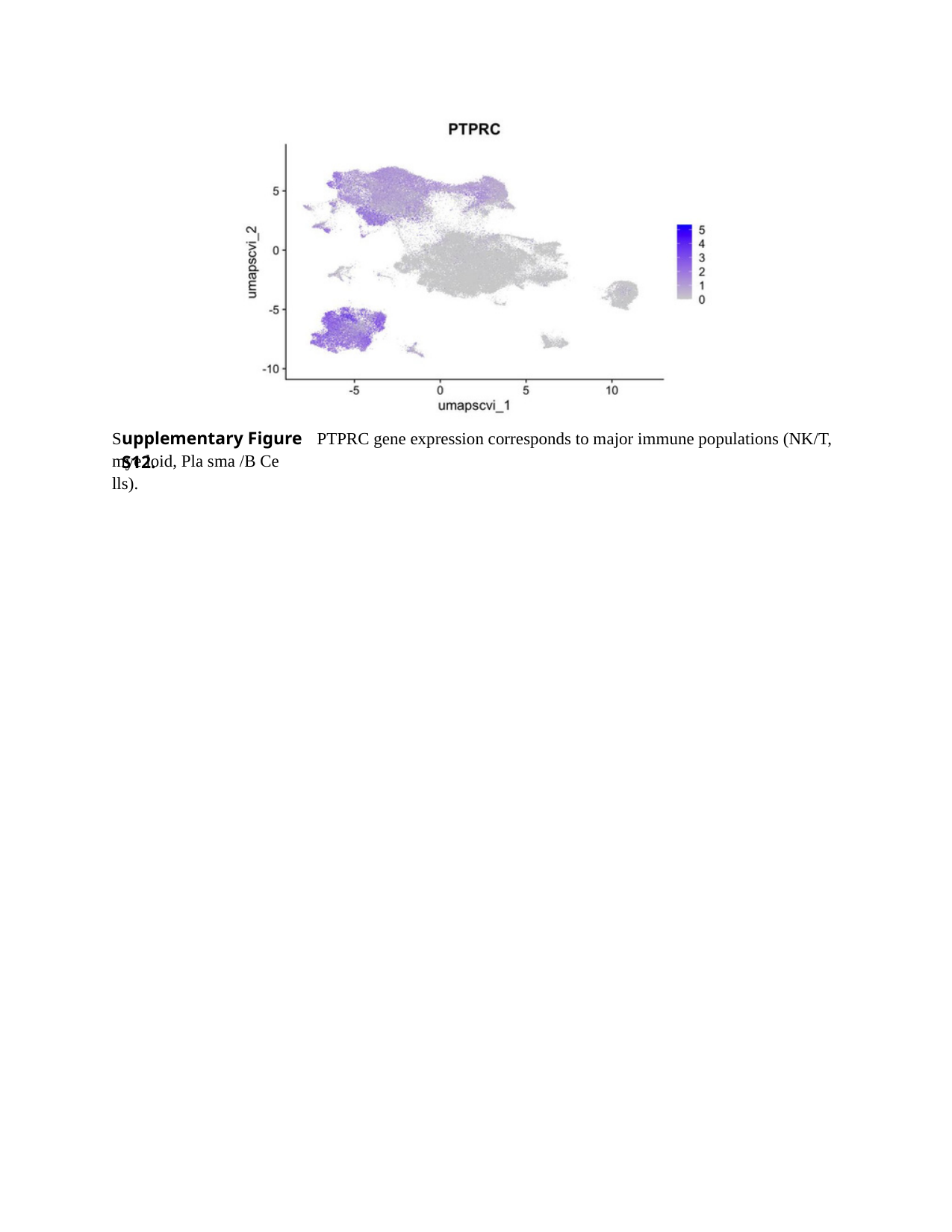

upplementary Figure S12.
PTPRC gene expression corresponds to major immune populations (NK/T,
S
mye loid, Pla sma /B Ce lls).

### Slide 13
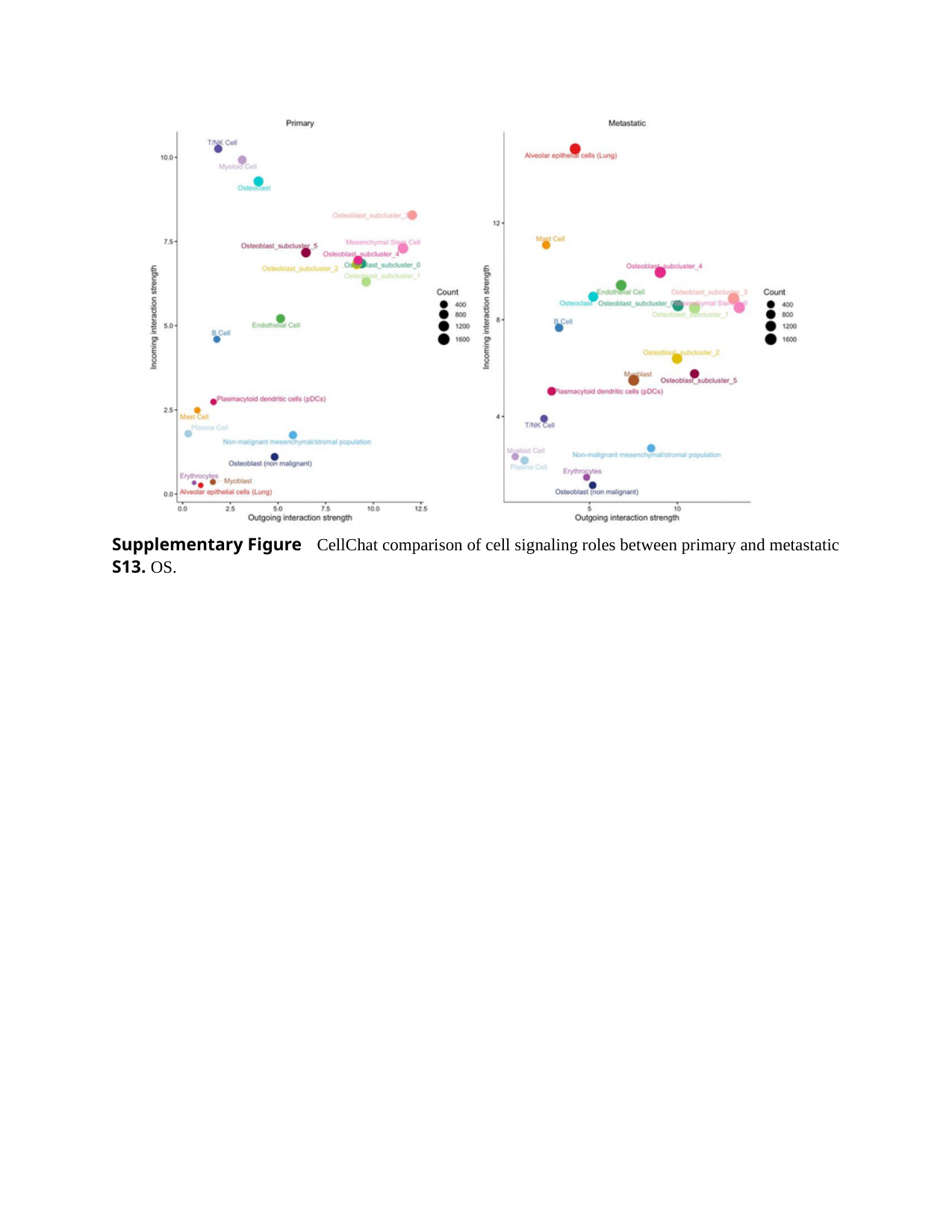

CellChat comparison of cell signaling roles between primary and metastatic
Supplementary Figure S13. OS.

### Slide 14
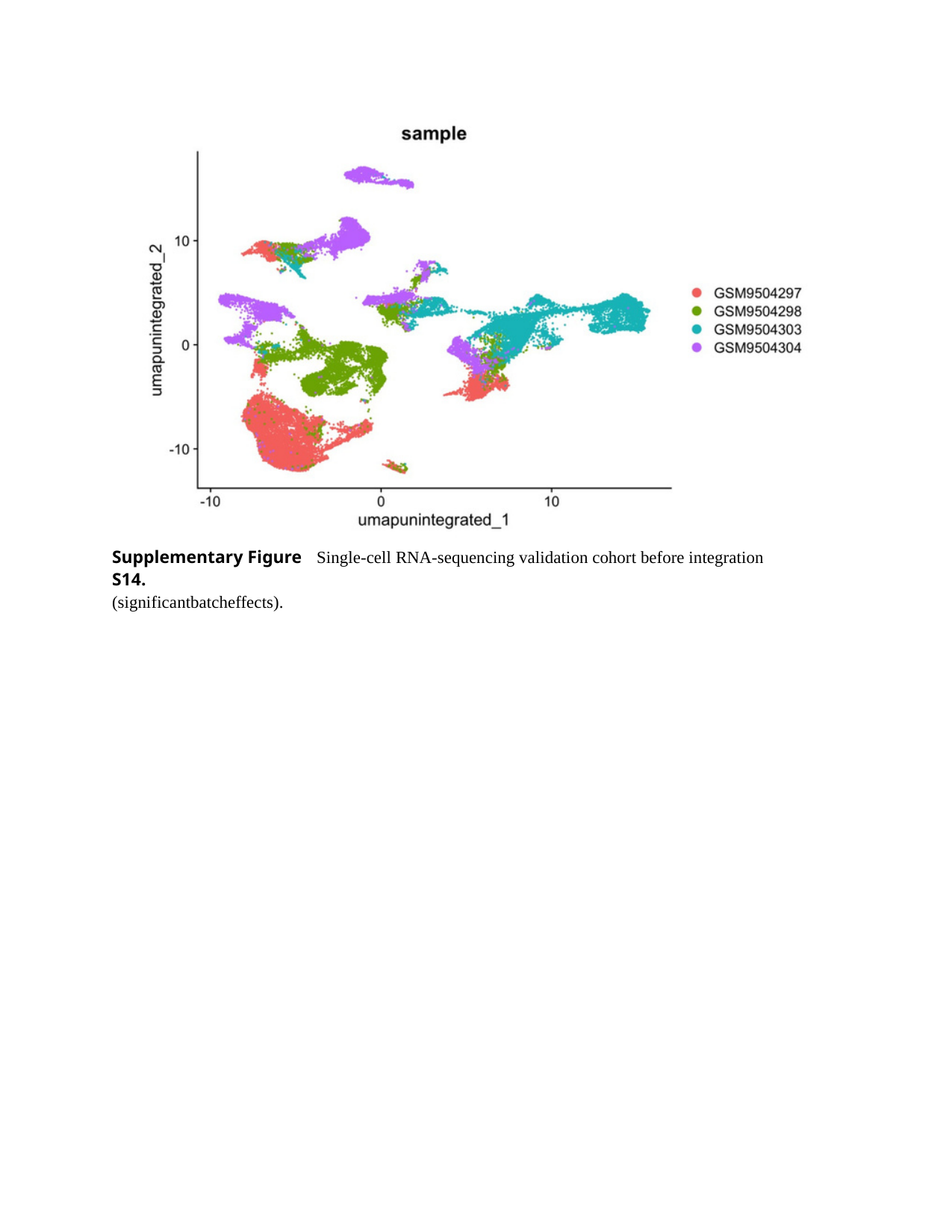

Single-cell RNA-sequencing validation cohort before integration
Supplementary Figure S14. (significantbatcheffects).

### Slide 15
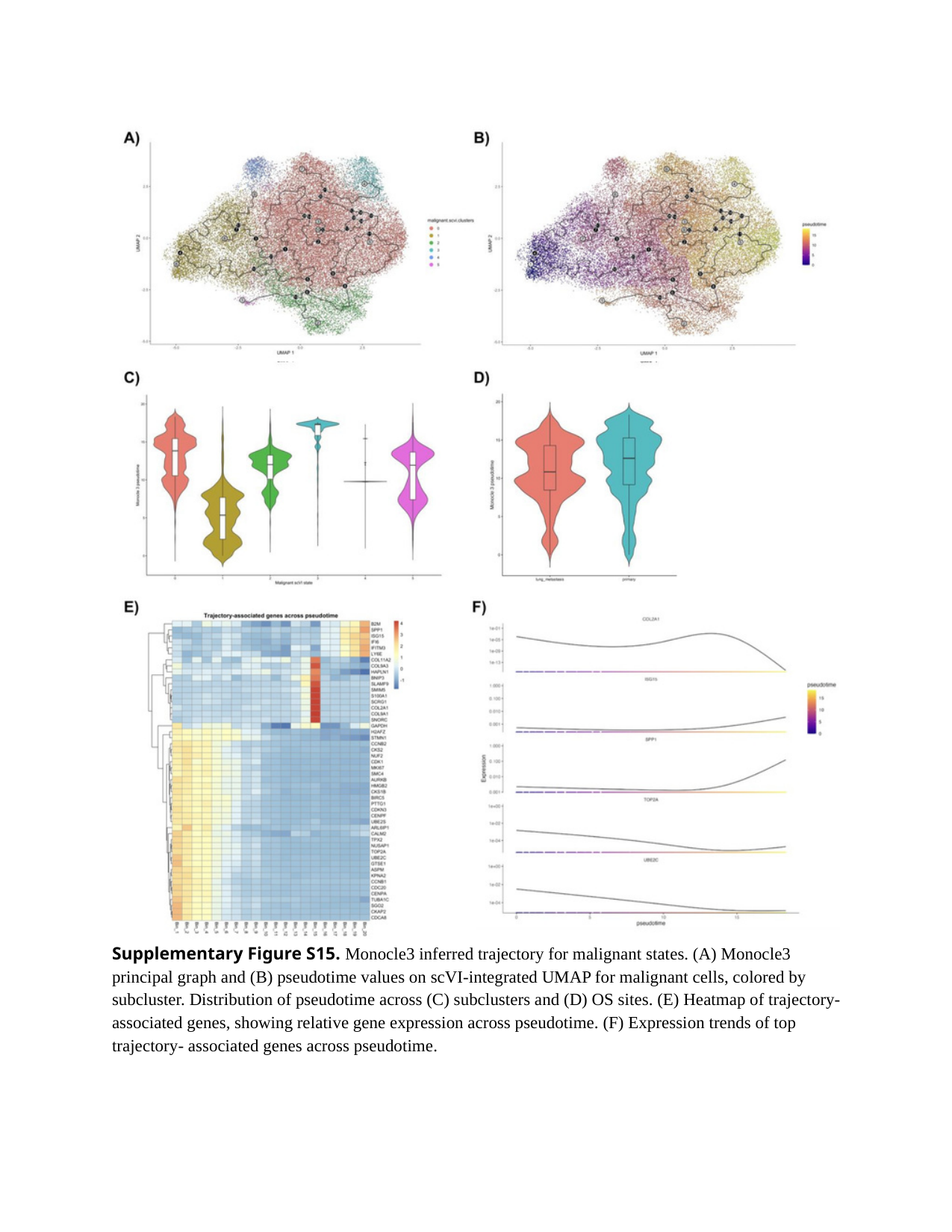

Supplementary Figure S15. Monocle3 inferred trajectory for malignant states. (A) Monocle3 principal graph and (B) pseudotime values on scVI-integrated UMAP for malignant cells, colored by subcluster. Distribution of pseudotime across (C) subclusters and (D) OS sites. (E) Heatmap of trajectory-associated genes, showing relative gene expression across pseudotime. (F) Expression trends of top trajectory- associated genes across pseudotime.

### Slide 16
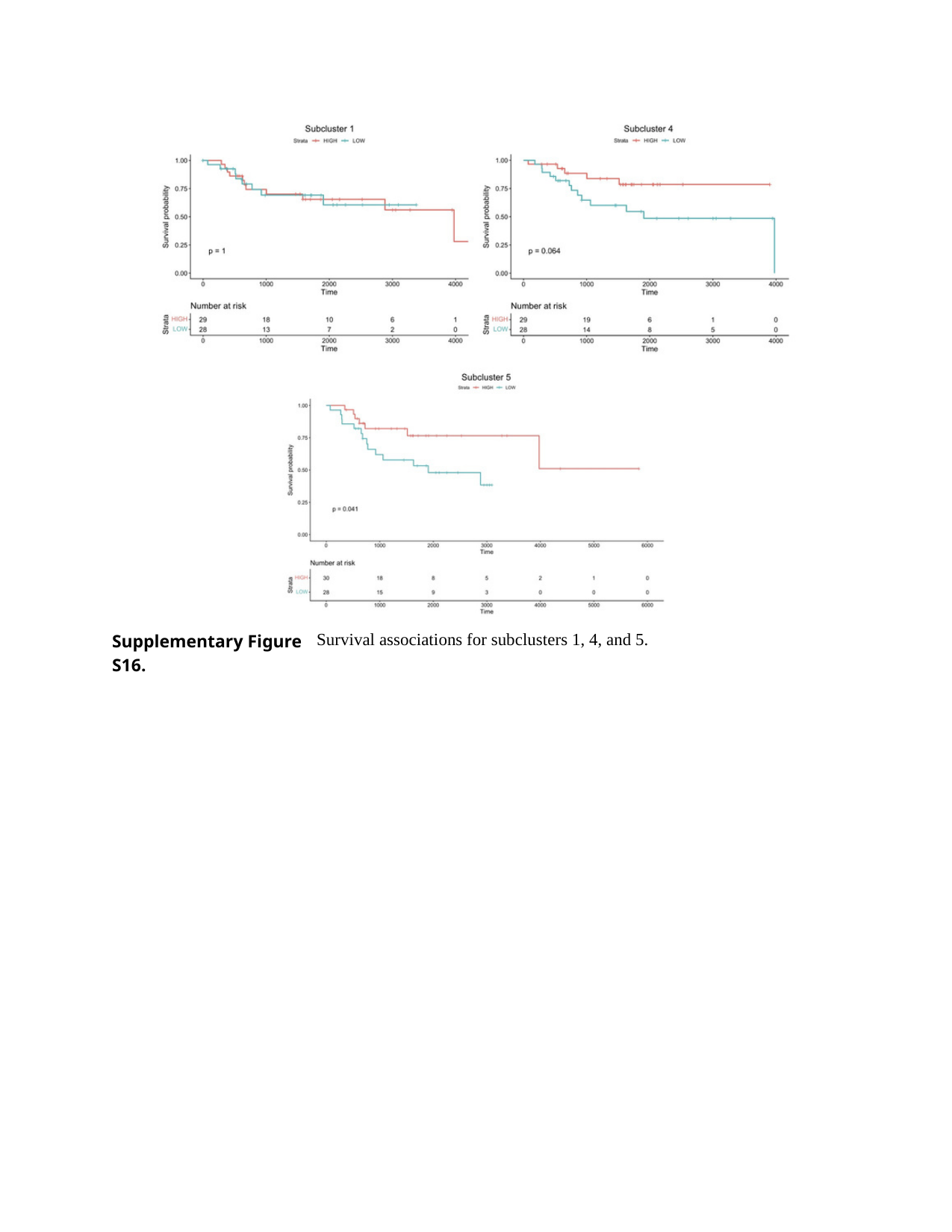

Survival associations for subclusters 1, 4, and 5.
Supplementary Figure S16.
